# Mitochondria-targeting O2 nanosensors enable 4D multiplexed optical metabolic imaging of cancer-associated fibroblast invasion

**DOI:** 10.64898/2026.12.04.771323

**Authors:** Gabriele Ferrari, Angela C. Debruyne, Matthias Schwar, Teresa Baldissera, Michele Cervellera, Andreas Russegger, Olivier De Wever, Katja Schenke-Layland, Julia Marzi, Sergey M. Borisov, Ruslan I. Dmitriev

**Author notes:** G. Ferrari, A.C. Debruyne contributed equally.

## Abstract

Cancer progression, cell invasiveness and interaction with extracellular matrix (ECM) critically depend on nutrient availability, mitochondrial activity and molecular oxygen (O_2_). To probe the mitochondrial oxygenation, we used reversible addition-fragmentation chain transfer (RAFT) polymerization method, to design O_2_-sensitive nanoparticles based on poly(methyl methacrylate) (PMMA) with variable content of triphenylphosphonium (TPP) groups, deep red (aza-BODIPY) and a near-infrared O_2_-sensitive (PtTPTBPF) dyes. We critically evaluated the resulting PMMA-TPP O_2_-nanosensors mitochondrial targeting using object and pixel-based co-localization methods and their sensing properties using intensity ratio and phosphorescence lifetime imaging microscopy (PLIM)-based readouts. To study the role of nutrient availability and ECM on cancer cell migration, we embedded spheroids of cancer-associated fibroblasts (CAFs) in a collagen type I matrix and developed a multiplexed live imaging pipeline including monitoring of oxygenation, mitochondrial polarization, cell autofluorescence and collagen. Subsequently, we performed imaging of mitochondrial oxygenation dynamics at the invasion front and within the spheroids, together with mitochondrial polarization (ΔΨm) by confocal FLIM, cellular NAD(P)H (two-photon FLIM) and the ECM remodeling via second harmonic generation (SHG). Using this pipeline, we found that low ECM stiffness (3 mg/mL collagen) and high glucose availability (10 mM) resulted in higher oxygenation of the invasive front, mitochondrial hyperpolarization and a more invasive phenotype compared to higher stiffness (6 mg/mL) and glucose starvation. Nevertheless, our analysis did not reveal significant O_2_ and mitochondrial polarization gradients across the invasive front suggesting that such gradients alone are not sufficient to depict the metabolic complexity and stratification of cancer invasion.

## Introduction

Mitochondria are key cellular organelles responsible for energy production in the form of adenosine triphosphate (ATP), as well as cofactors such as NAD(P)H and FAD, through the oxidative phosphorylation process, the final stage of glucose metabolism and glycolysis. This makes them the main consumers of molecular oxygen (O_2_) in the cell [1], [2]. O_2_ is not uniformly distributed across the living body and normally varies across the range of 15∼100 mmHg [3], [4], [5], [6], resulting in hypoxia, the reduced O_2_ availability, as a tissue-specific phenomenon. Under hypoxic conditions, cells regulate the cellular redox state via the production of reactive oxygen (ROS) and nitrogen (RNS) species, as well as stabilization of hypoxia-inducible factor (HIF)-1α, initiating the cellular response to hypoxia [7], [8], [9]. Subsequently, hypoxia modulates stemness and differentiation of cells within the stem cell niche [10], [11], [12]: for instance, the development of human embryo is regulated by the hypoxic environment and the HIF pathway [13]. Hypoxia is also one of the hallmarks of cancer and drivers of cancer progression [14], [15] promoting angiogenesis and cell migration via the HIF pathway [16], [17]. Cancer spheroids are promising multicellular 3D in vitro models that can partially recapitulate the 3D cytoarchitecture of solid tumors, enabling the formation of hypoxic core [18], [19]. Hypoxia- and microenvironment-driven cancer invasion are tightly connected with the function of cancer-associated fibroblasts (CAFs) [20], [21], which, in turn, can be also influenced by the increased extracellular matrix (ECM) stiffness, indicating a more aggressive phenotype in several tumors [22].

Quantifying O_2_ in living cells and tissues can be achieved by electrochemical/solid-state sensing, optical-based phosphorescence quenching and other methods [23], [24], [25]. Optical methods are the least invasive, offering spatial mapping of dynamic O_2_ distribution across live tissues [26]. Common quenched phosphorescence-based O_2_ imaging approaches combine hydrophobic phosphorescent dyes with amphiphilic polymers or peptides to form nanoparticles (NPs), small molecule and supramolecular conjugates to achieve delivering the resulting phosphorescent probes into the cells [27], [28], [29], [30], [31], [32]. The polymers employed in production of nanoparticle sensors can be functionalized for subcellular delivery, e.g. for the mitochondrial targeting, remaining as one of the most attractive research avenues in this field [33]. Thus, triphenylphosphonium (TPP) functional group, harboring positive charge and amphiphilicity, has been widely used to achieve mitochondrial co-localization for imaging, as well as in drug delivery. For instance, TPP-loaded NPs have been developed to target mitochondria, measure their intramitochondrial O_2_ concentration [34] and enhance the effect of photodynamic therapy [35], [36]. Similarly, small molecules such as BODIPY modified with TPP groups have also been used to target and image mitochondria [37]. However, many reported studies suffer from poorly addressed co-localization with mitochondria, employing the qualitative image overlay or the line profile co-localization approaches with no clear reporting of the used coefficients for quantification. Only Mai and colleagues reported quantification via Manders Overlap Coefficient [37], although its improvement compared to the more common Pearson Correlation Coefficient is still debated [38].

Mitochondria are motile and polarized organelles that continuously undergo fusion and fission [39]. However, it is rarely appreciated that these processes occur while maintaining an inner mitochondrial potential required for oxidative phosphorylation. The growing evidence indicate that the dysfunction of dynamically polarized mitochondria is associated not only with cancers [40], [41] but also with a plethora of other pathological conditions including ischemia [42], [43], [44], lung diseases [45], [46], neurodegenerative disorders [47], [48], [49] and diabetes [50]. Surprisingly, O_2_ imaging is rarely used for assessing mitochondrial viability. O_2_ imaging can be multiplexed with other optical techniques, including intensity-based measurements of organelle / mitochondrial mobility and fluorescence lifetime imaging microscopy (FLIM)-based assessment of mitochondrial membrane potential or the cellular redox state, via e.g. two-photon FLIM of NAD(P)H and FAD [51], [52]. Such measurement approaches are becoming increasingly attractive for multiplexing and combining different metabolic readouts [53], or coupling FLIM with second harmonic generation imaging, enabling assessment of ECM maturation within three-dimensional tissue models [54], [55].

Previously, we demonstrated the successful application of the nanoprecipitation method [56] to incorporate deep-red aza-BODIPY and near-infrared metalloporphyrin PtTPTBPF into RL-100 based nanoparticles termed “MMIR” for the semi-quantitative assessment of cellular O_2_ gradients within the living multicellular cancer spheroids. The nanosensor spectral properties allow the use of a single excitation light source to excite both dyes within the deep red region of the visible spectrum, mitigating its phototoxicity [57].

Here, we performed systematic analysis of modification of the deep-red MMIR nanosensor to achieve intracellular mitochondrial-targeting, using a block polymer prepared via reversible addition-fragmentation chain transfer (RAFT) polymerization that relies on hydrophobic poly(methyl methacrylate) and hydrophilic poly(4-vinylbenzyl(triphenyl)phosphonium) blocks to target mitochondria. With the critical analysis of co-localization, we achieved improved mitochondrial targeting of the TPP-nanosensors, enabling measurements under both one-photon (1P) and two-photon (2P) excitation modes with ratiometric and lifetime-based readouts. To appropriately quantify mitochondrial targeting across different cell types, we used a combined pixel-by-pixel, object-based, and generalized colocalization approaches across cell lines using linear mixed effect models. Subsequently, we developed an imaging pipeline to multiplex oxygenation readouts with mitochondrial polarization and mitochondrial mobility via tetramethylrhodamine, methyl ester (TMRM) staining [58], autofluorescence of cofactor NAD(P)H via 1P and 2P-FLIM microscopies and matrix remodeling via SHG imaging. Finally, we used the selected nanosensor to investigate the combined time-dependent effects of glucose availability and matrix stiffness within a 3D model of matrix-invading cancer-associated fibroblasts. A concentric layered separation enabled resolving radial gradients and the metabolic stratification from the core to the periphery and invasive front of the model.

## Materials and methods

### Chemicals

Methyl methacrylate (MMA) and 4-vinylbenzyl(triphenyl)phosphonium chloride (VBTPCl) were from Sigma-Aldrich, 4-cyano-4-(dodecylsulfanylthiocarbonyl)sulfanylpentanoic acid (chain transfer agent, CTA) from TCI Europe, azo-bis(isobutyronitril) (AIBN) was from Acros Organics, N,N-dimethylformamide (DMF) from Roth (chemical structures are reported in supplementary Fig. S1). The other solvents were purchased from Fisher Scientific. Deuterated dimethylsulfoxide (DMSO-d6) was obtained from Deutero and aluminum oxide 90 N from Macherey-Nagel. To remove inhibitors prior to polymerization, MMA was passed through a plug of aluminum oxide, VBTPCl was triturated with toluene, washed with pentane and dried under reduced pressure.

Oxygen indicator platinum(II) meso-tetra(4-fluorophenyl)tetrabenzoporphyrin (PtTPTBPF) was prepared as described previously [59]. The reference dye (BF_2_ chelate of (3,5-diphenyl-1H-pyrrol-2-yl)(3,5-diphenylpyrrol-2-ylidene)amine, “aza-BODIPY”) was synthesized according to the published protocol [60]. AIBN was recrystallized from methanol. DMF was dried over 4Å molecular sieves.

### Cell culture and microscopy materials

DMEM for imaging media (high/low glucose media preparation) was from Thermo Fisher Scientific (A1443001), DMEM for regular cell growth was from Thermo Fisher Scientific (61965026), McCoy’s 5A was from VWR (392-0420, Belgium), GlutaMAX was from Thermo Fisher Scientific (35050-061), sodium pyruvate was from Gibco (11360070), PBS was from Gibco (18912014), trypsin was from Thermo Fisher Scientific (25300-062), Fetal Bovine Serum (FBS) was from Thermo Fisher Scientific (12-605-010), D(+)-glucose was from Fisher Chemical (10141520).

Cell culture plasticware was from VWR (Belgium). Glass bottom (180 µm thickness) inert microscopy dishes were purchased from Ibidi GmbH (Germany). All fluorescent tracers were purchased from Invitrogen (Belgium): Sytox Green (S7020), Hoechst 33342 (H3570), MitoTracker Green (M7514), and tetramethylrhodamine, methyl ester (TMRM)(T668). CellTiter-Glo Luminescent Cell Viability assay (G7571) was from Promega (Belgium). BCA protein assay kit was from Thermo Fisher Scientific (23227). 3D Petri Dish micromolds (Z764000-6EA) were from MicroTissue Inc. (USA). Rat tail collagen I was isolated according to a previously published protocol [61].

#### Synthesis of block polymers via RAFT polymerization

8 g (79.9 mmol) of methyl methacrylate, 215 mg (0.533 mmol) of CTA and 17.5 mg (0.107 mmol) of azobis(isobutyronitril) were added into a dry 100 mL Schlenk flask and dissolved in 40 mL of water-free DMF. The yellow solution was carefully deoxygenated by bubbling nitrogen under argon counterflow and heavy stirring for 15 min. Subsequently, the flask was sealed under slight argon overpressure, placed in a preheated oil bath (60 °C ± 2 °C) and stirred for 48 h. The reaction was quenched by cooling down with a liquid nitrogen bath and then warmed to room temperature.

Aliquots of ∼12 mL of this solution were transferred into 4 dry and tared 25 mL Schlenk flasks under argon flow. The exact amount of transferred solution was determined gravimetrically and the content of the PMMA macroCTA was calculated based on the initial content of methyl methacrylate (17.5 w%). For preparation of polymers with targeted 2.5, 5, 10 and 20 mol% of VBTPCl, 27, 53, 113 and 250 µmol of solid VBTPCl and an additional quantity of AIBN (1.33 µmol) for each 1 mmol of methyl methacrylate were added respectively. Due to small overall amounts of AIBN needed, it was added as a solution in DMF (25 mg/mL). For the polymer with 20 mol% of VBTPCl, 2 mL of DMF was additionally added to ensure complete dissolution of the solids. After addition of all components the solutions were again deoxygenated and heated at 60 °C for ∼90 h.

After cooling, the yellow solutions were added dropwise into a 10-fold excess of diethyl ether to precipitate the polymer. The sediment was recovered via filtration through a polypropylene frit. The polymer was subsequently redissolved in the mixture of acetone and methanol (9+1 vol) and precipitated again in diethyl ether. The collected product was washed with pentane and dried overnight in a vacuum drying cabinet at 65 °C. The polymers were obtained in yields exceeding 90%.

In order to remove polar impurities, the polymers were subjected to dialysis. 1 g of the respective polymer was dissolved in the mixture of 5 mL acetone and 1 mL methanol. 40 mL of deionized water were quickly added under vigorous stirring. The resulting dispersion was then dialyzed against deionized water (used in ∼300-fold excess in respect to the organic solvents) for 24 h, then again for 72 h using fresh deionized water. 16 mm diameter tubing of regenerated cellulose (MEMBRA-CEL® dialysis tubing, SERVA Electrophoresis GmbH, MWCO 7 kDa) was used. The resulting aqueous dispersions of the polymers were lyophilized, resulting in voluminous, slightly yellowish powder.

The polymer for GPC measurements which is solely composed of PMMA was prepared in the same way as described above. However, the work-up was performed after the first step (synthesis of PMMA macroCTA). The polymer was precipitated in 20-fold volume of water, the precipitate collected and dissolved in acetone and precipitated again by adding the solution into water under stirring. This operation was repeated one more time and the resulting polymer was finally dried under reduced pressure. A block polymer for preliminary experiments such as initial colocalization studies and cytocompatibility was prepared similarly as described above with several modifications starting from 0.93 g methyl methacrylate (the inhibitor was not removed) in 5 mL anhydrous DMF and using 10 mol% of VBTPCl. Deoxygenation at both stages was performed via four freeze-pump-thaw cycles and the synthesis of PMMA macroCTA was performed for 24 h. The block polymer was precipitated in saturated sodium chloride solution, washed three times with water and dried under reduced pressure at 65 °C. This material is further referred to as “15% TPP” and its ^1^H NMR spectra is reported in Fig. S3.

#### Preparation of blank water-dispersible nanoparticles

25 mg of the polymer were dissolved in a mixture of 7.5 mL of acetone and 0.83 mL of methanol. 40 mL of deionized water were rapidly added to the vigorously stirred polymer solution. The resulting dispersion of nanoparticles was transferred into a 100 mL round-bottom flask and the organic solvents and some water were removed at reduced pressure at 45 °C. The clear colorless dispersion was concentrated to about 12.5 ml (∼ 2 mg nanoparticles per 1 mL). Finally, it was filtered through a plug of cotton to remove some aggregates that formed during evaporation.

#### Preparation of stained nanoparticles

50 mg of the polymer were dissolved in a mixture of 2.5 mL acetone and 0.83 mL MeOH. Then, 5 mL acetone containing 0.5 mg PtTPTBPF and 0.5 mg aza-BODIPY were added. 30 mL of deionized water were rapidly added to the vigorously stirred solution. The organic solvents were removed via dialysis using the regenerated cellulose tubing. Finally, the dispersion was filtered through a cotton plug to remove dust particles. Polymer concentration of the obtained samples ranged from 0.81 to 0.95 mg/mL due to different osmotic water uptake.

#### Physicochemical characterization

##### NMR

^1^H NMR spectra (Fig. S3-S7, Supplementary Info) were acquired in DMSO-d6 on a JNM-ECZL spectrometer (JEOL, Japan) operating at 400 MHz frequency. In order to maintain low viscosity, a solution of 5 mg of polymer in 600 µl DMSO-d6 was used. Proton relaxation delay was set to 10 s. To determine the ratio of the incorporated monomers, the signals arising from the 3 methyl ester protons of methyl methacrylate were compared to signals of 15 aromatic protons of VBTPCl.

##### DLS measurements

Zeta potential of the nanoparticles were assessed via Zetasizer Nano ZS from Malvern. Only blank nanoparticles were investigated since efficient absorption of the reference dye at the laser wavelength of Zetasizer prevented characterization of dye-doped nanoparticles.

##### GPC measurements

Determination of size distribution of polymers with gel permeation chromatography was done on a Shimadzu System at the Institute for Chemistry and Technology of Materials of Graz University of Technology. A guard column of MZ-Gel SDplus 50x8mm and columns MZ-Gel SDplus Linear 5µm, 300x8mm were used, in connection with a RID 20A refractive index detector. The samples were dissolved in tetrahydrofuran and filtered through a 0.45 µm PTFE filter prior to measurement.

##### Absorption and emission spectra, luminescence decay times, O_2_ response

Absorption spectra were acquired on an Agilent Cary 60 UV-VIS spectrophotometer from Agilent Technologies. Emission and excitation spectra were acquired on a Fluorolog-3 luminescence spectrometer from Horiba Scientific (Germany) equipped with a NIR sensitive R2658 photomultiplier from Hamamatsu (Japan). The measurements were performed in 10 mm screw-capped quartz cuvettes (Starna Scientific, UK). Oxygen concentration was adjusted by bubbling gas mixtures through the dispersion (flow 30 ml/min). The gas composition was controlled with two mass-flow controllers from Voegtlin (www.voegtlin.com) using compressed air and nitrogen (99.999 % purity, Air Liquide, Austria). To avoid foam formation, the oxygen response in presence of serum (10% vol) was investigated by introducing the gas mixtures for 1 h into the head-space of the cuvette and continuously stirring the solution with a magnetic stirring bar.

Luminescence decays were recorded on the same instrument using a DeltaHub module (Horiba, Germany) and either a 456 nm “SpectraLED” or 635 nm “NanoLED” (both from Horiba) as an excitation source for phosphorescence and fluorescence decays, respectively. The decays were acquired in the emission maxima of the PtTPTBPF and aza-BODIPY, respectively.

##### TEM

Morphology and size distribution were investigated for all synthesized TPP-nanoparticles by drop casting (20-50 µg/ml, 2 µl) and dried overnight on Formvar/Carbon-coated hexagonal copper mesh grids (FCF200H-CU-TB, Electron Microscopy Sciences). Nanoparticles were observed on the transmission electron microscope JEM 1010 (Jeol, Ltd, Japan) equipped with a charge-coupled device side-mounted Veleta camera (Emsis, Germany). Nanoparticle size was measured manually using ImageJ software (NIH, USA).

##### Cell culture

#### 2D cell culture

Human colorectal adenocarcinoma cancer associated fibroblasts CT5.3hTERT (CAFs) [62] were obtained from the Laboratory of Experimental Cancer Research, Ghent University. HCT116 and HepG2 were purchased from ATCC. All cell lines were cultured in a humidified atmosphere at 37 °C, ambient O_2_, and 5% CO_2_. At 90% confluency cells were detached with 0.25% trypsin/ 1 mM EDTA solution and passaged. All cell lines were cultured in antibiotic-free conditions and regularly tested for mycoplasma and bacterial contamination at Cell & Tissue Culture Core (CTC2, Ghent University). Media composition and passage ratios are reported in supplementary table ST1.

#### 3D cell culture: spheroids formation and matrix invasion assay

CAFs spheroids were formed according to a previously published protocol using an 81 microwells mold by MicroTissues® [63]. Briefly, 180 mL of cell suspension was added to the agarose mold to form 81 spheroids with 500 cells per spheroid and 20 mg/mL 20% TPP nanoparticles. 4 days after seeding, the spheroids were collected and embedded in domes of 10 µL collagen solution at the desired concentration on an untreated Ibidi µ-Slide 8 well high with glass bottom. Every 5 minutes the dish was flipped to avoid spheroids from touching the bottom of the dish. After 30 minutes the collagen was completely solidified, and media with the desired composition was added to the wells. Spheroids were then incubated up to 72 hours to allow matrix invasion. Collagen type I from rat tail was isolated according to a previously published protocol [61]. Prior to imaging, media was replaced with imaging media with 10 nM TMRM. SHG intensity data were analyzed in Fiji software [64], stratification analysis, area and sprout length were processed in Napari [65], TMRM and NAD(P)H lifetime were analyzed in GSLab software [66]. For lifetime values, mean tau was extracted for statistical analysis, median *g* and *s* coordinates were extracted for combined phasor plots in R Studio.

##### Live cell microscopy Imaging media

During live imaging experiments, culture media was replaced with imaging media (IM), prepared with non-phenol red containing DMEM (D5030 Sigma-Aldrich) buffered with 10 mM HEPES-Na, pH 7.4 and supplemented with 10 mM D-glucose, 2 mM GlutaMax and 1 mM sodium pyruvate.

##### Loading of cells with nanoparticles and fluorescent labels

MMIR1 and other O_2_ sensitive NPs were added during seeding and kept in the growth media. Prior to imaging the NPs were washed by replacing basal media with imaging media. Mitotracker Green was incubated (200 nM, 1 h) in growth media and replaced with fresh imaging media prior to imaging. TMRM was added in imaging media at final concentration of 10 nM and incubated at least 15 minutes prior to imaging, with no final washing.

##### Confocal, two-photon and FLIM microscopy

Confocal (single photon, 1P), two-photon (2P) and FLIM microscopy for colocalization, mitochondrial polarization, mitochondrial mobility, NAD(P)H/FAD and Second Harmonic Generation (SHG) were performed on an inverted Stellaris 8 FALCON Dive microscope, (Leica Microsystems, Ghent Light Microscopy Core, Ghent University), equipped with a Mai Tai HP multiphoton laser (690–1040 nm), AOM, variable beam expander, 4Tune 3-channel emission module, with HyD RLD NDD and PMT detectors, HC PL Apo 10 ×/0.4 air, HC Fluotar 25 ×/0.95 W, HC PL Apo 40 ×/1.25 GLYC corr, HC PL Apo 63 ×/1.4 oil objectives, white-light laser, HyD X, HyD R and HyD S detectors, temperature/CO_2_-controlled incubator (Okolab), and dedicated LAS X acquisition and analysis software (ver. 4.6.0 and ver. 4.8.1). Phasor analysis was carried out in GSLab software [66]. Full imaging settings are reported in supplementary tables ST2 and ST3.

##### Colocalization experiments

Cells were seeded on a pre-coated (min 2 h) microscopy dishes (mixture of collagen IV (0.007%) and poly-D-lysine (0.003%), to promote adhesion. Prior to the imaging, cells were counterstained with mitochondrial tracers MitoTracker Green and TMRM as indicated above. Images were acquired with the confocal microscope setup were processed and analyzed using Fiji [64] and the plugin JaCoP [67]. Pearson Correlation Coefficient and Object-Based colocalization were calculated. For the object-based approach, center of mass-particles coincidence algorithm was used. Data were plotted and processes in R studio for statistical analysis. Staining efficiency using the reference dye was calculated using the confocal dataset for CAFs, HCT116 and HepG2 cells. Average intensity of the reference dye was quantified for staining in endosomes/lysosomes (dot-like morphology) and endosomal escape (homogeneous intracellular staining) with background subtraction using manual selection in Fiji. Graphs were plotted using GraphPad Prism.

##### Mitochondrial polarization and mobility

Cells were seeded and loaded with O_2_-sensitive nanoparticles. Prior to imaging, media was replaced with imaging media with 10 nM TMRM. Images were acquired using Stellaris 8 FALCON microscope and lifetime values of TMRM were recorded (Supplementary table ST2). Data were plotted in R Studio and represented as mean ± SD. Mitochondria mobility was evaluated by recording timelapses of 5 frames and analyzed using the Nellie plugin available for Napari [65], [68].

##### ATP assay

The effect of nanoparticles on the total cell ATP production was investigated using the CellTiter-Glo® Luminescent Cell Viability assay (Promega), according to the manufacturer’s protocol. 2D cells were seeded on a flat-bottom 96-well plate and stained overnight with the nanoparticles (0-50 µg/mL). Total luminescence was recorded for 250 ms using the multimode microplate reader Varioskan LUX (Thermo Scientific). ATP data were normalized by the protein content as described previously [69].

#### 2P excitation/emission spectra

CAFs were seeded on a microscopy dish and left to adhere, stained with 20%TPP nanoparticles (10 µg/mL, overnight) and measured on Stellaris 8 FALCON microscope with settings described in table ST2.

#### O_2_ calibration in spheroids

Calibration of the nanoparticles was performed in CAFs spheroids of 500 cells/spheroid size, stained with 20% TPP nanoparticles (20 µg/mL, added at spheroid formation, 4 days of growth) fixed in 4% paraformaldehyde (30 min) and preserved in phosphate buffered saline (PBS) at 4 °C. Multiphoton Phosphorescence Lifetime Imaging Microscopy (PLIM) was performed on a Zeiss LSM 880 (Carl Zeiss GmbH), equipped with a two-channel NDD BiG2.0 GaAsP PMT detector coupled with a TCSPC SPC-160 unit (Becker & Hickl GmbH, Berlin, Germany) and a Digital Delay Generator (DDG-210_A, Becker & Hickl GmbH, Berlin, Germany). The PtTPTBPF dye in the nanoparticles was excited with a Ti:Sapphire femtosecond laser at 770 nm (MaiTai HP Spectra Physics), while aza-BODIPY dye was excited with a HeNe 633 nm (non-pulsed) laser. Acquisition details are reported in Supplementary table ST4. Phosphorescence lifetime decays were fitted with a monoexponential fit in SPCImage (Version 9.0.73.2) using Weighted Least Square algorithm and tail enhanced fit; average χ² were below 1.12 to ensure goodness of fitting. PLIM-Phasor plot was generated with PhasorPy [70] and R Studio. The Stern-Volmer equations used for calibration are:

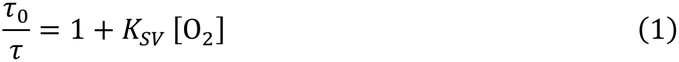

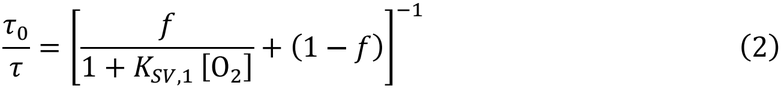

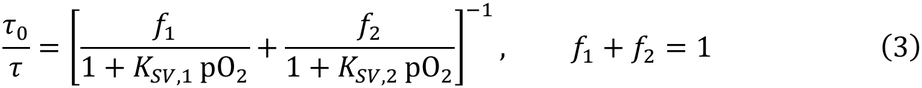

Where (1) is the linear model, (2) is the simplified two-site model, and (3) is the full two-site model. *τ*_0_ is the unquenched lifetime (pO_2_=0); K_SV_/K_SV,1_/K_SV,2_ are the quenching constants and f/f_1_/f_2_ are their fractional contributions. Conversion of the quenching constants from % of air saturation^-1^ to µM was carried out using assumption of 1.3*10^-5^ mol m^-3^ Pa^-1^ as Henry’s constant *k_H_* [71] and equations (4) and (5).

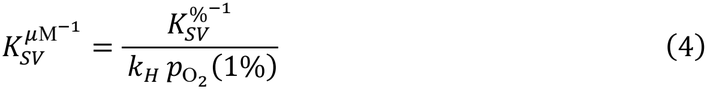

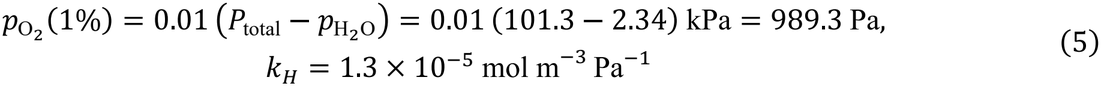

##### Data Assessment and Statistics

Data were analyzed and plotted in R Studio. Normality was tested using Shapiro-Wilk test. For normally distributed data ANOVA test was performed, followed up (if significant) by Tukey HSD post-hoc test. Alternatively, we used Kruskal-Wallis followed by Dunn’s Test. All the pairwise comparisons were corrected with Banjamini-Hochberg correction for multiple comparisons. For grouped colocalization analysis, original data were transformed according to equations (6) and (7) and Linear Mixed Effect (LME) models were performed in R Studio with rlem package. The LME models were compared with ANOVA test. If positive, it was followed by pairwise post-hoc t-tests using approximated degrees of freedom and Holm correction. The null LME model had only random intercepts (e.g. cell line, timepoint, treatment conditions) while the full LME model included TPP % as fixed effect. Data were plotted as mean ± SD or median ± SD, the specific representation is reported in the caption of each plot. Significance levels were represented as follows: * = p-value < 0.05, ** = p-value < 0.01, *** = p-value < 0.001, **** = p-value < 0.0001. ATP assays were analyzed in GraphPad Prism.

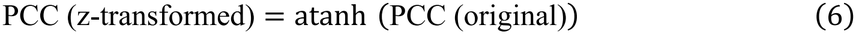

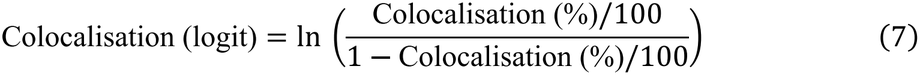

### Data availability

Raw files of physicochemical characterization and microscopy experiments, the code, original graphs and statistical reports are available from the corresponding author upon reasonable request. Raw Inkscape files are not publicly shared to protect the original creative and artistic process behind the figure design.

## Results and discussion

### Design, synthesis and characterization of the TPP nanosensors

Modification of small molecules and nanoparticles with triphenylphosphonium (TPP) groups represents an attractive approach for their mitochondrial targeting and delivery [72], [73], [74]. While reported to be successful for targeting [75], there is a general lack of knowledge on the structure-activity relationships on this modification in respect to targeting of the O_2_ sensing probes and their application with such 3D tissue models as spheroids and organoids. Many O_2_ sensing nanoprobes are produced via incorporation of phosphorescent oxygen indicator dye into polymeric nanoparticles that additionally bear functional groups (e.g. quaternary ammonium groups) for water dispersibility and targeting [76], [77]. Here, PMMA-based polymers were chosen since their oxygen permeability matches the phosphorescence lifetime of the most common oxygen indicators based on Pt(II) porphyrin complexes, achieving τ ∼ 60 µs at anoxic conditions. This ensures optimal quenching dynamics and sensitivity of the resulting sensor probe in biological systems. Recently, we reported design of long-wavelength nanosensors, utilizing a NIR emitting platinum(II) tetrabenzoporphyrin PtTPTBPF as an oxygen indicator [59]. Oxygen sensitivity is achieved via phosphorescence quenching of the dye PtTPTBPF, with decreasing phosphorescence intensity and lifetime reflecting increased oxygenation [25], [78]. However, since the phosphorescence lifetime imaging readout is rarely present across the commercial off-the-shelf microscopes [79], a reference red-emitting oxygen-insensitive aza-BODIPY dye, was incorporated into the nanoparticles to additionally enable ratiometric imaging. The ratio between the intensity of aza-BODIPY and the intensity of PtTPTBPF is proportional to the environmental O_2_ levels.

The previous generation MMIR nanoparticles relied on a commercially available Rl-100 polymer representing essentially PMMA with additional quaternary ammonium groups for water dispersibility and improved interaction with cell membranes. Since analogous materials bearing TPP groups were not commercially available, in the current study we prepared a set of block polymers on PMMA basis that bear poly(4-vinylbenzyl(triphenyl)phosphonium) blocks of variable length. Utilization of RAFT polymerization method allowed preparation of a hydrophobic PMMA block that was further extended by the TPP-bearing block (Fig. 1A, Fig. S1-S2). Subsequent dissolving these polymers in acetone (containing small amounts of methanol) along with the previously utilized oxygen indicator PtTPTBPF and the reference aza-BODIPY dye, enabled obtaining the nanoparticles via nanoprecipitation method, upon fast addition of deionized water to the solution and subsequent removal of the organic solvents via evaporation under reduced pressure or dialysis.

**Figure 1.**
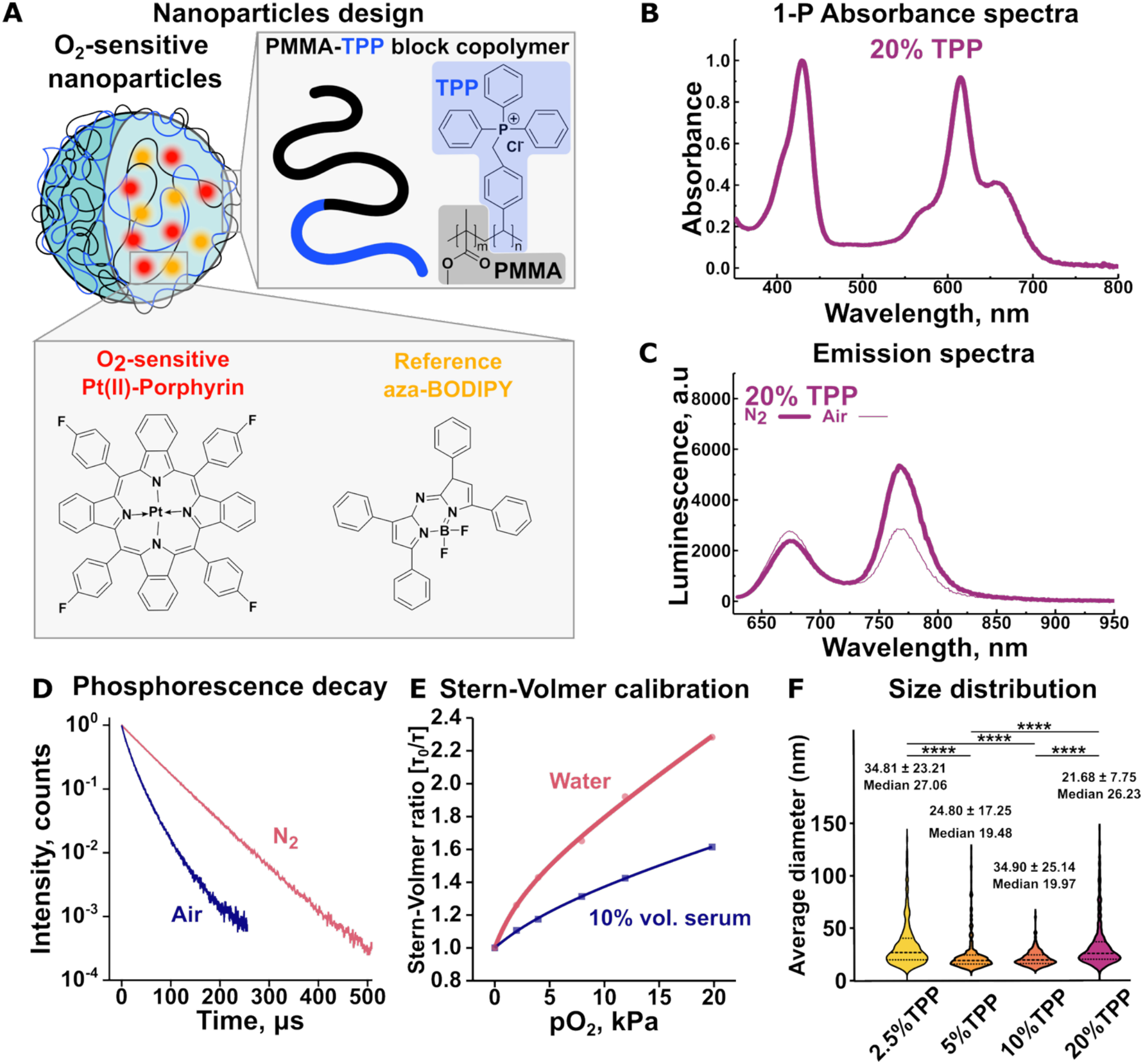
Design and physicochemical characterisation of nanosensors. (A) Chemical structures of the block polymers prepared via RAFT polymerization and the luminescent dopants -the O_2_-sensitive dye (PtTPTBPF) and the reference dye (aza-BODIPY); schematic representation of the oxygen sensitive nanoparticles prepared via nanoprecipitation of the block copolymers (B) 1-P absorption spectrum of the aqueous dispersions of PMMA-TPP nanoparticles with 20% TPP. The absorption spectrum is normalized to the absorbance of the Soret band of the PtTPTBPF. In all cases the nanoparticles nominally contain 1% wt. of PtTPTBPF and 1% wt. of aza-BODIPY dye. (C) Emission spectra of the same 20% TPP nanoparticles in air-saturated and anoxic aqueous dispersions (λ_exc_ = 615 nm). (D) phosphorescent decays of the aqueous dispersion of the 20% TPP nanoparticles at anoxic and air-saturated conditions (λ_exc_ = 456 nm, λ_em_ = 769 nm). (E) Stern-Volmer plots of the 20% TPP nanoparticles in pure water and with 10% vol. of serum, fitting details are reported in supplementary table ST5. All the photophysical measurements are conducted at 23 °C. (F) size distribution computed based on the TEM images (dashed lines indicate mean and IQR, **** = p-value < 0.0001).

In order to establish structure-property relationships between the amount of TPP groups and live cell staining, we manufactured 4 polymers with theoretical content of 2.5, 5, 10 and 20 mol% of 4-vinylbenzyl(triphenyl)phosphonium. ^1^H-NMR spectroscopy (Supplementary figures S3-S7) revealed that in all cases the TPP-containing block was successfully incorporated into the polymer. The ratio of the protons originating from the -CH_3_ groups of PMMA and the aromatic protons originating from the 3 pendant phenyl groups of TPP indicated of the ratio between the two building blocks. As estimated from the NMR spectra, the content of TPP in the prepared polymers was 2.7, 5.2, 12 and 24 mol% which was close to the targeted theoretical content of 2.5, 5, 10 and 20 mol%, respectively. This allowed to conclude that the method provides a control over the number charged TPP groups incorporated into the block polymer.

Determination of molecular weight distribution for the block polymers via gel permeation chromatography was unfortunately not successful due to severe smearing of the polymers in the GPC column, potentially due to the amphiphilic nature of the block polymer. Therefore, we analyzed the molecular weight distribution of the PMMA block by stopping the reaction after the first step (Figure S2). The obtained M_n_ and M_w_ values were 11,000 and 13,000 Da respectively, resulting in a PDI of 1.2. Based on the GPC and NMR analysis, we calculated the M_n_ of the block polymers, yielding an estimation of 12,000, 14,000, 17,000 and 25,000, for 2.5, 5, 10 and 20 mol% of TPP, respectively.

Determination of the size of the nanoparticles via dynamic light scattering (DLS) was not possible since the conventionally used 633 nm laser also excites their fluorescence [59], [80]. We therefore analyzed the size of the dye-doped nanoparticles using transmission electron microscopy (TEM, Fig S11). TEM revealed a broad size distribution with the median sizes remained between ∼19 and ∼27 nm (Fig. 1F). All formulations (blank particles without dyes) had a positive Z-potential (obtained with DLS of non-doped NPs) with +33 mV for the 2.5% TPP and much higher values for other particles (+50 to + 55 mV, Table 1). Z-potential also correlated well with the stability of the particles: all the dispersions did not show any turbidity, but air bubbling through the solutions for 15 min produced visible aggregates (turbid dispersion) in case of nanoparticles with 2.5% TPP. Under the same conditions, only slight turbidity for the particles with 5% TPP was observed whereas no visible change in dispersion appearance was noticed for particles with 10 and 20% TPP.

**Table 1.** Properties of the nanoparticles prepared from the block polymers: size distribution as determined by TEM, zeta potential, phosphorescent decay time of the PtTPTBPF (λ_max_ 769 nm) at air-saturated and anoxic conditions, fluorescence decay time of aza-BODIPY (λ_max_ 675 nm) in PMMA-TPP beads.

| **Polymer** | **Size (TEM), nm** | **Zeta potential, mV** | **τ<sub>air</sub> (phos), µs** | **τ<sub>N2</sub> (phos), µs** | **τ<sub>0</sub>/τ (phos)** | **τ (fluor), ns** |
|---|---|---|---|---|---|---|
| 2.5% TPP | 35±23, median 27 | 33 | 27.7* | 49.9* | 1.80 | 3.93* |
| 5% TPP | 25±17, median 19 | 51 | 28.4* | 54.5* | 1.92 | 4.62* |
| 10% TPP | 35±20, median 20 | 55 | 25.1* | 56.4 | 2.25 | 4.80* |
| 20% TPP | 22±8, median 26 | 50 | 23.9* | 57.7 | 2.41 | 4.93* |

\*Average lifetime: non-monoexponential decay

Absorption spectra of the nanoparticles confirmed the presence of both dyes (PtTPTBPF with maxima at around 430 and 615 nm and aza-BODIPY with the maximum at around 650 nm) across all of the formulations (Fig. 1B). However, the aza-BODIPY absorbance decreased with increasing TPP content (Fig. S9). This data likely indicates partial decomposition of the aza-BODIPY dye (probably due to loss of BF_2_ group) upon immobilization into the nanoparticles with a high number of charged groups. Although the nanoparticles were still suitable for ratiometric measurements in our experiments, utilization of a different reference fluorescent emitter can represent a potential future improvement.

As expected, all the nanoparticles showed dual emission corresponding to the reference dye (λ_max_ = 675 nm) and the oxygen indicator (λ_max_ = 769 nm) and were thus suitable for ratiometric measurements (Fig 1C, S9). Measurement of the phosphorescence and fluorescence decay times provides important insights into the behavior of both dyes in the particles: we observed an increase of the τ_0_ (phosphorescence lifetime in anoxic conditions) with increasing concentration of TPP blocks (Table 1). At the same time, the decay time measured in air decreased with the increase of TPP modification, indicating higher oxygen permeability of the nanoparticles with high TPP content (Table 1). Notably, although the phosphorescence decay τ_0_ deviated from mono-exponential behavior in case of 2.5% and 5% nanoparticles, it became mono-exponential for the 10% and 20% nanoparticles under the anoxic conditions (Fig. 1D, S10). We suggest that longer polar chains could promote better separation of the hydrophobic and hydrophilic domains upon formation of the nanoparticles and thus encapsulation of the oxygen indicator into the core resulted in lower polarity and higher oxygen permeability. The decay times, however, were not mono-exponential at high oxygen concentrations indicating heterogeneity of the polymeric matrix properties in respect to oxygen permeability.

Interestingly, the fluorescence decay time of the aza-BODIPY dye also increased with increasing TPP content (Table 1) indicating that despite the partial decomposition during the immobilization, the environment of the particles with higher TPP content is generally favorable for both dyes (Fig. S10).

Investigation of nanosensors quenching by molecular oxygen revealed non-linear Stern-Volmer relationship (Fig. 1E), confirming the variability of the oxygen quenching efficiency within the polymer. This situation is typical for polymer-immobilized oxygen indicators, and the quenching behavior can be described with the two-site model [81] (Equation 3, Materials and Methods). Addition of fetal bovine serum (FBS) significantly reduced the oxygen sensitivity (Figure 1E) indicating some protein interactions with the immobilized indicator, most likely the molecules located close to the surface of the nanoparticles. This effect was due to modulation of the oxygen permeability of the environment and not the phosphorescence quenching, since the phosphorescence decay time was almost not affected by serum (τ_0_ = 57 µs). To test suitability of the nanoparticles under two-photon (2P) microscopy, we measured excitation and emission spectra (Fig. S8 A): both aza-BODIPY and the PtTPTBPF were excitable with 2P laser in a range between 770 and 880 nm. The aza-BODIPY showed an emission peak at ∼670 nm, not sensitive to deoxygenation, while the PtTPTBPF showed an O_2_-sensitive peak between 760 and 790 nm. Although the 2P excitation of the PtTPTBPF was not very efficient (Fig. S8 B), this data shows that potentially TPP nanosensors could be also visualized with 2P excitation mode.

### TPP modification targets nanosensor to the mitochondria in a cell-specific fashion

While TPP modification is a popular mitochondrial targeting strategy, its cell specificity and systematic quantification of colocalization are often poorly addressed in literature. The easiest way to qualitatively evaluate colocalization is by image overlay [82] or line profile [83], [84], however these approaches are far from being quantitative. More correct quantification could be done in a pixel-by-pixel analysis, or using an object-based approach [85]. Among the pixel-by-pixel methods, Pearson Correlation Coefficient (PCC) is the most used approach [67], ranging from -1 (perfect anticorrelation) to +1 (perfect correlation) values, representing the slope of the correlation curve of the intensities of the two channels. However, PCC is sensitive to large intensity differences between the two used channels and does not differentiate colocalization reciprocity, e.g. channel A could largely colocalize with channel B but not *vice versa.* Moreover, for small objects PCC is influenced by the point spread function. To overcome this limitation, it is possible to use an object-based approach and distinguish between the percentage of colocalization of each channel reciprocally [86], however this would require good signal-to-noise ratio images for correct objects edge detection [87]. Since nanoparticles and nanosensors mostly enter the cell via mixed endocytosis [88], [89], with minor exceptions [90], it is expected that they will internalise in a cell-specific manner, with potentially different efficacy of their endosomal escape, subsequent mitochondrial targeting and resulting differences in intracellular intensity [27], [91], [92], [93].

To evaluate mitochondrial targeting of the PMMA-TPP nanoparticles, we therefore employed three different cell lines of human cancer origin (colorectal carcinoma HCT116, hepatocellular carcinoma HepG2, colon cancer-associated fibroblasts CAFs) and two tracers with different mitochondrial staining mechanisms (MitoTracker Green and TMRM), enabling discrimination of non-polarized and polarized mitochondria, respectively [94]. Quantification was carried out using both a pixel-by-pixel approach (PCC) and an object-based method. Briefly, the images of the nanoparticles and the mitochondrial tracers were binarized, then every object in the binarized image of the nanoparticles was converted into its geometrical centre. Successful colocalization was counted when the geometrical centre fell within the area of the objects identified by the mitochondrial tracers (Fig 2B), yielding a percentage index.

**Figure 2.**
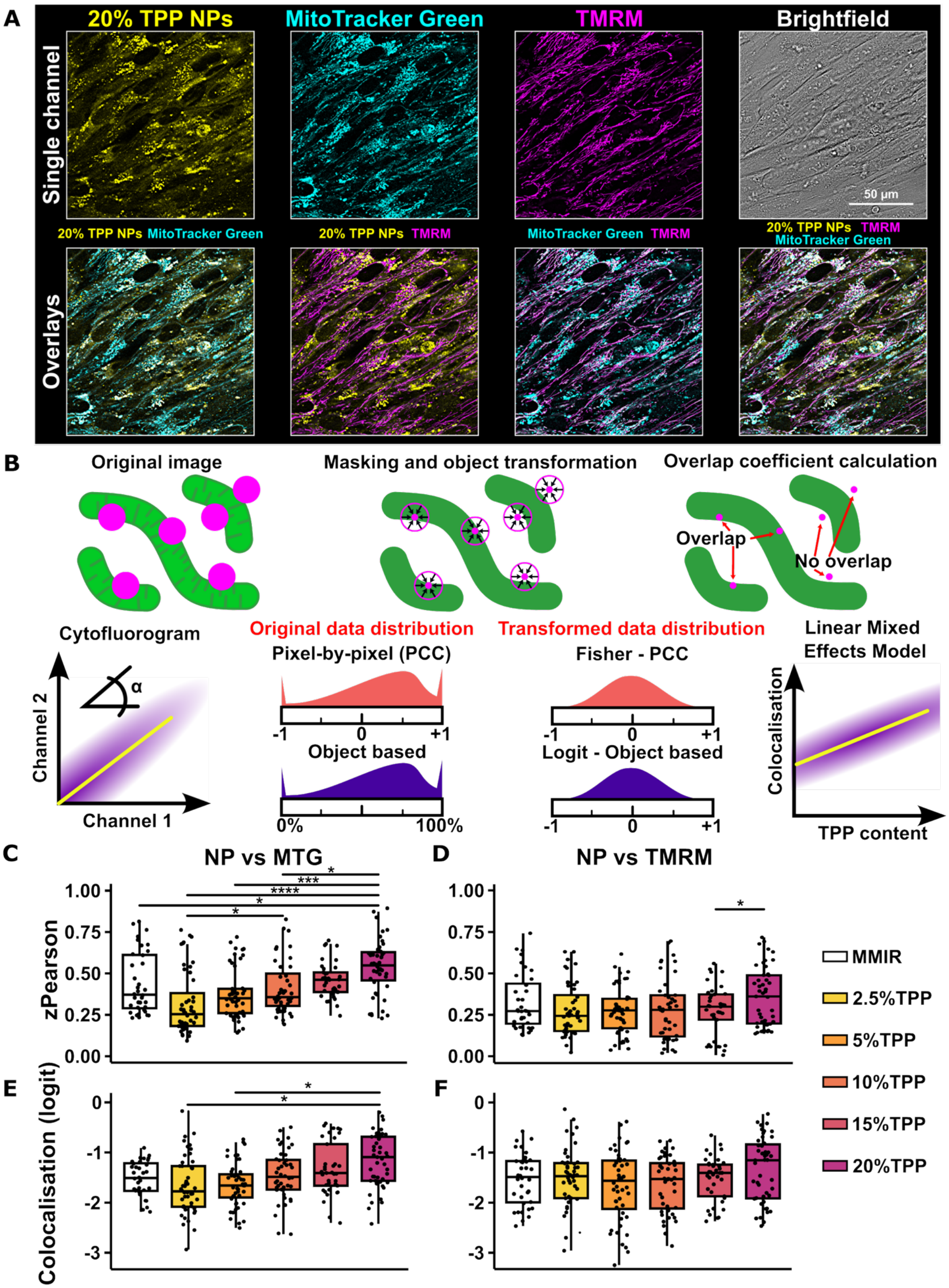
Mitochondrial targeting and colocalization strategy. (A) Representative image of the reference channel of the 20% TPP nanoparticle (yellow) in CAFs co-stained with MitoTracker Green (cyan) and TMRM (magenta). Pairiwise and 3-channel overlay are displayed in the second row. (B) Colocalization algorithms for image analysis: Object-based approach and pixel-by-pixel approach are employed on multiple cell lines. The object-based approach consists of masking organelles structure highlighted by the mitochondrial tracers and the nanoparticles, then the nanoparticles masks are converted into their geometrical centre and overlapped with the masks of the mitochondrial tracers (either TMRM or MitoTracker Green). Both Pearson Correlation Coefficient (PCC, the slope of the correlation plot between the two channels named Cytofluorogram) and the object-based colocalization data are transformed (Fisher z-transformation and logit transformation respectively) and used to build a linear mixed effect model (LME) to consider cell-line variability and generalize the relationship between TPP content and mitochondrial targeting. (C) LME model of transformed Pearson Correlation Coefficient between TPP-based NPs with 2.5%, 5%, 10%, 20% TPP, MMIR NPs, and preliminary TPP NPs with 15% TPP with MitoTracker green and (D) TMRM on CAFs, HepG2 and HCT116. The same dataset was analysed with the object-based approach in (E) with MitoTracker Green and (F) TMRM. The boxplots show the median and IQR, the whiskers indicate 1.5xIQR, pairwise post-hoc t-tests using approximated degrees of freedom, significance levels are represented as follows: * = p-value < 0.05, *** = p-value < 0.001, **** = p-value < 0.0001, each dot represents one image of separate wells.

Initial live imaging experiments proved that the quantification of the colocalization was challenged by the following phenomena: 1) mitochondria undergo continuous fusion and fission [51], [95], [96], making acquisition speed and magnification of paramount importance for achieving high spatial resolution and contrast; 2) conventional fluorescent mitochondrial tracers are small molecules that enter the mitochondria while the TPP-modified nanoparticles are larger and could remain at the mitochondrial periphery, implying that the two images would never perfectly overlap; 3) the morphology of the adherent cells could drastically affect the quantification of the colocalization, since e.g. HCT116 and HepG2 cells have big nuclei and limited cytoplasmic area, contrasting well spreading CAFs with better discrimination of subcellular structures. Fig 2A shows co-staining of CAFs with 20%TPP nanoparticles, MitoTracker Green, and TMRM. The nanoparticles displayed mostly peripheral mitochondrial staining while the mitochondrial dye tracers were internalized by the mitochondria and highlighted the whole mitochondrial structure, making quantification of colocalization difficult. The well-spread cell morphology allowed for enhanced structural definition compared to the HCT116 and HepG2 cell lines (Fig S13 – S15).

In CAF and HCT116 cells the nanoparticles showed similar trends in colocalization with MitoTracker Green: increasing TPP content yielded increasing PCC and object-based colocalization (Fig. S16 i and iv, S17 i and iv), confirmed in HCT116 (Fig S16 vii, S17 vii). NPs colocalization with TMRM in cells without a well-spread morphology (HCT116 and HepG2) followed the same trend as the colocalization with MitoTracker Green (Fig S16 v and viii, S17 v and viii), while in CAFs this correlation was not visible (Fig S16 ii, S17 ii). Indeed, in CAFs the colocalization with MitoTracker Green or TMRM was poorly predictive of each other (Fig S16 i ii, S17 i ii). These results confirm that mitochondrial targeting could be cell line-specific and that quantification could be affected by the cell morphology. Moreover, staining efficiency and endosomal escape were proven to be different phenomena supporting the need of testing mitochondrial targeting with multiple different cell lines (Fig S18). In particular, the staining efficiency and the endosomal escape increased with increased TPP content up to 10% and dropped at 20% TPP, and differed across cell lines. To compare colocalization data from different cell lines and demonstrate a general relationship between TPP-content within nanoparticles and colocalization with mitochondria, we used a linear mixed effect model, where the TPP content is used as a fixed predictor while the cell line is modelled as a random effect, where data were transformed using Fisher z-transformation for PCC and logit transformation for the object-based approach. This approach allowed overcoming the limitation of using only one cell line, helping to observe the overall trend across the cell lines. With such pooled data, we demonstrated that mitochondrial targeting correlated positively with TPP content, with both MitoTracker Green and TMRM using PCC and the object-based approach (Fig 2C-F). This conclusion would not be possible if considering the cell lines separately (Fig. S16-S17) as PCC and the object-based approach performed differently in cells with different morphology. As an internal control, we analysed the colocalization between MitoTracker Green and TMRM to evaluate if the nanoparticles would change the balance of total and polarised mitochondria (Fig S16 iii vi ix, S17 ii vi, ix). A linear mixed effect model combining the results of the different cell lines demonstrated that only the 2.5% TPP nanoparticles were mildly affecting the balance of total and polarized mitochondria (Fig S12 A, B). Moreover, the colocalization with MitoTracker Green was a good predictor of the colocalization with TMRM only by using the PCC and not the object-based approach (Fig S13C, D). For these reasons, when designing organelles-targeting molecules, we advocate for the use of multiple cell lines with different morphologies, different tracers of the same organelles, and compute colocalization using both a pixel-by-pixel approach and an object-based method, as they are not always predictive of each other. Where low spatial structural definition precludes an object-based analysis, we recommend reporting both PCC and Manders colocalization coefficients (M1 and M2) [97]. Overall, the colocalization results indicated that the nanoparticles with 20% TPP had the highest mitochondrial targeting properties using both approaches (median PCC ∼0.5; median object-based colocalization ∼33%) while accounting for cell line variability (Fig. 2C-F).

### TPP-modified nanosensors display negligible effect on cell and mitochondrial viability

Mitochondria are involved in ATP production and regulation of the cell redox balance; proper assessment of mitochondrial metabolism is therefore crucial for mitochondrial targeting probes development. Thus, we focused on in-depth assessment of potential cyto- and mito-toxic effects of TPP-modified nanosensor: in addition to routinely used analysis of ATP production [98], we also looked at direct effects on mitochondrial mobility, polarisation as well as overall cell redox balance, assessed with two-photon NAD(P)H-FLIM [99].

We found that the total cell ATP production was not affected by any of the nanoparticles regardless of the TPP content (Fig. 3 A). The nanoparticles with 20% TPP showed a mild increase in ATP production at higher concentrations (>10 mg/mL), suggesting increased mitochondrial activity. However, with nanoparticles used at low concentration this effect was not statistically different from an unstained control (Fig. 3 B). After stimulation with FCCP, an uncoupler dissipating the inner mitochondrial membrane potential, the drop in ATP production remained comparable to control, indicating that ATP production was not significantly affected by the nanoparticles (Fig. 3 C, D). Next, we investigated mitochondrial mobility by timelapse live microscopy and measured organelles’ velocity, acceleration, solidity and area using Nellie [68], a plugin available for Napari [65]. The distributions of the linear velocity (Fig. 3 E), linear acceleration (Fig S19 A), angular velocity (Fig S19 B), angular acceleration (Fig S19 C), solidity (Fig. 3 G) and area (Fig. 3 H) were not affected indicating that the physiological mitochondrial trafficking remained unchanged. To evaluate the effect on the inner mitochondrial membrane potential, we measured the fluorescence lifetime of TMRM [100], [101]. This dye stains mitochondria in a polarization-dependent manner: higher mitochondrial polarization leads to increased accumulation and self-quenching resulting in decreased intensity and shorter lifetime in more polarized mitochondria. TMRM lifetime showed that the nanoparticles did not have an impact on mitochondrial polarisation (Fig. 3 H). Measurement of autofluorescent cofactor NAD(P)H lifetime by 2P-FLIM did not show a metabolism-related lifetime shift, however FAD showed a reduced fluorescence lifetime and intensity in the cells stained with 20%TPP nanoparticles (Fig 3 I, J). This finding was in agreement with a potential minor increase in oxidative phosphorylation observed also in the ATP production experiment. Collectively, we found that TPP-modified nanosensors did not show major disruptive effects on cell energy production, indicating their compatibility with live imaging experiments as O_2_-sensitive nanosensors. Considering the negligible effect on cell, mitochondrial viability and the strongest mitochondrial targeting, we focused on the nanoparticles with 20% TPP content in the following biological experiments including CAFs spheroids.

**Figure 3.**
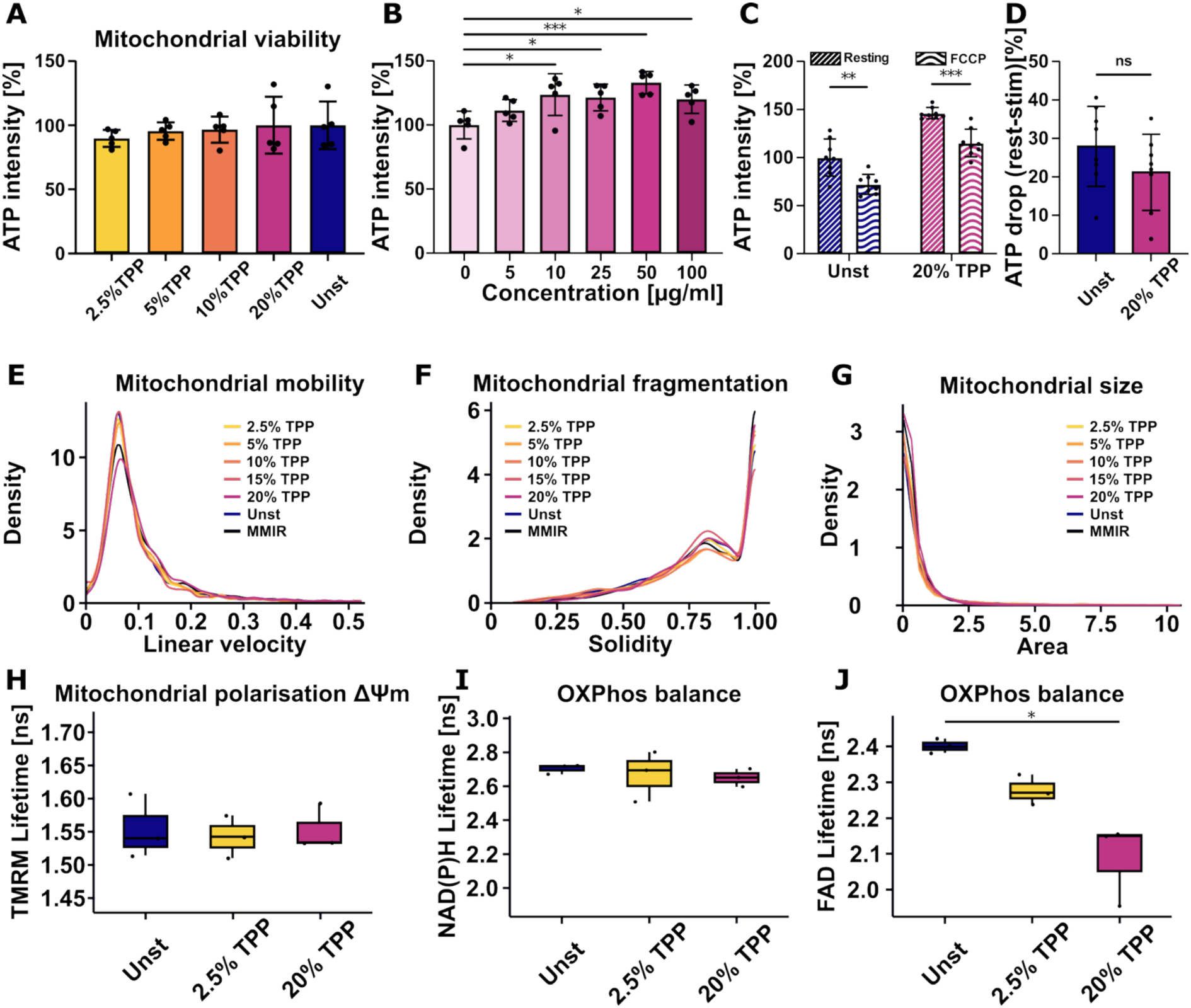
Evaluation of cyto- and mito-toxicity of TPP-modified nanosensors with CAFs. (A) CellTiter-Glo Luminescent Cell Viability assay (Promega) shows no statistical cellular toxicity ATP production of CAFs stained with TPP nanoparticles (10 µg/mL) with varying TPP amount. (B) ATP production is mildly increased in CAFs stained with 20%TPP nanoparticles at concentration equal or higher than 10 µg/mL. (C),(D) Effect of 20% TPP nanoparticles on mitochondrial dynamics: ATP production before and after stimulation with FCCP shows the same mitochondrial activity with unstained and stained (10 µg/mL) cells. (E) Mitochondrial mobility, (F) fragmentation and (G) size distributions in CAFs loaded with nanoparticles with 2.5%, 5%, 10%, 20% TPP, MMIR NPs, and preliminary TPP NPs with 15% TPP. (H) Mitochondrial polarisation (ΔΨ*_m_*) is evaluated via 1P-FLIM of TMRM (Kruskal-Wallis p-value = 0.957), while (I)(J) OxPhos balance is evaluated with 2P-FLIM of cofactors NAD(P)H (anova p-value =0.786) and FAD (Kruskal-Wallis p-value = 0.027, pairwise comparison by Dunn’s Test and Holm correction) in CAFs loaded with nanoparticles with low (2.5%) and high (20%) TPP content. Bar plots show mean ± SD, boxplots show the median and IQR, the whiskers indicate 1.5xIQR, significance levels are represented as follows: * = p-value < 0.05, ** = p-value < 0.01, *** = p-value < 0.001, each dot represents the average of three images per well.

#### Characterization of TPP-modified nanosensor as a multi-modal O2 probe

Similar to previously designed non-targeting nanoparticles, TPP-modified nanosensors can be potentially compatible with multiple detection modes, including intensity-based (single wavelength or ratiometric) and phosphorescence lifetime-measuring readouts: PLIM, microplate reader-based time-resolved fluorescence, widefield, confocal or two-photon microscopies [28], [29], [59], [102].

With our primary aim of using the TPP nanosensors in quantitative microscopy, we therefore characterised its compatibility in ratiometric and PLIM detection modes, considering their superiority compared to single-channel intensity-based measurement [102]. Classically employed ratiometric readout uses the ratio between the intensity of reference divided by the intensity of O_2_-sensitive channels [59], [103], [104] or *vice versa* [105], [106], [107], [108]. This quantification method can still be prone to inaccuracies in case of low pixel intensity [109] and extreme outliers [110], [111], while the generalized polarisation (GP, computed as ratio between the difference and the sum of the intensities of the two channels) bound to the range -1 to +1 units[112] can offer mathematically more stable and a more preferrable approach to ratiometric measurements. Time-resolved measurements remain the most reliable compared to intensity-based approaches [113], [114].

The symmetric metalloporphyrin dyes are usually poorly excitable with 2P, but we found that PtTPTBPF brightness was sufficient for O_2_ sensing when incorporated into the nanoparticles (Fig 4A, Fig. S8). Adherent CAF cells were loaded with the nanoparticles and spectra were acquired. PtTPTBPF/aza-BODIPY showed 2P excitation spectra peaking at around 785 nm and emission peaks at around 560 nm and 675 nm, with no visible band at 760 nm, potentially due to the O_2_ quenching at ambient air. We further stained CAFs spheroids with 20%TPP nanoparticles, fixed them and tested the O_2_ sensitivity using 2P-PLIM, from 20 to 0% O_2_, which resulted in lifetime values (Fig 4B) spanning 10 µs, from about 22.5 µs at 20% O_2_ to almost 32.5 µs in deoxygenated conditions (Fig. 4D). The calibration curve was then fitted using a linear, simplified and a full two-site Stern-Volmer model [28], [29], [81], [115], [116], [117] (Fig. 4E, Equations 1-3 Materials and Methods). As shown in Fig. 4D, the quenching phenomena was not linear, comparable to the previously reported O_2_ nanosensors and chemical conjugate sensor probes [92] (Fig. 4E). However, the full two-site model (f_1_ = 0.3605, f_2_ = 0.6395, K_sv1_ = 0.011 [µM^-1^] and K_sv2_ < 0.0000 [µM^-1^], Pseudo-R^2^ = 0.9968) collapsed to the simplified two-site model (f_1_ = 0.36, 1-f1 = 0.64 and K_sv1_ = 0.011 µM^-1^, Pseudo-R^2^ = 0.9968) indicating negligible effect of the second K_sv_. The phosphorescence decays from Fig. 4B also indicated that a qualitative assessment of the decays was sufficient to discriminate changes in oxygenation. Similarly, we tested the O_2_ nanosensor in the increasingly popular phasor approach [118] (Fig, 4C). We advocate for the use of the phasor approach in PLIM experiments for its ease of use, not relying on sometimes arbitrary and computationally expensive fitting procedure. The ratiometric and GP approaches resulted both in following a linear O_2_-dependent relationship where higher values were associated with higher oxygenation and a broader dynamic range in the case of GP (∼23% increase), although this indeed could be affected by acquisition parameters such as laser power and acquisition time (Fig 4F). Unexpectedly, the radial profile did not show a reduction of extreme values with GP compared to ratio when approaching the low-intensity outer part of the spheroid (Fig 4G, 4H, 4I). This can be explained by the absence of such outliers in our specific samples, but we expect the GP to be in general less sensitive to extreme values for its confined range. Fig 4J shows the combined calibration images of the 20% TPP-stained spheroids using phosphorescence lifetime (2P-PLIM), ratio or GP.

**Figure 4.**
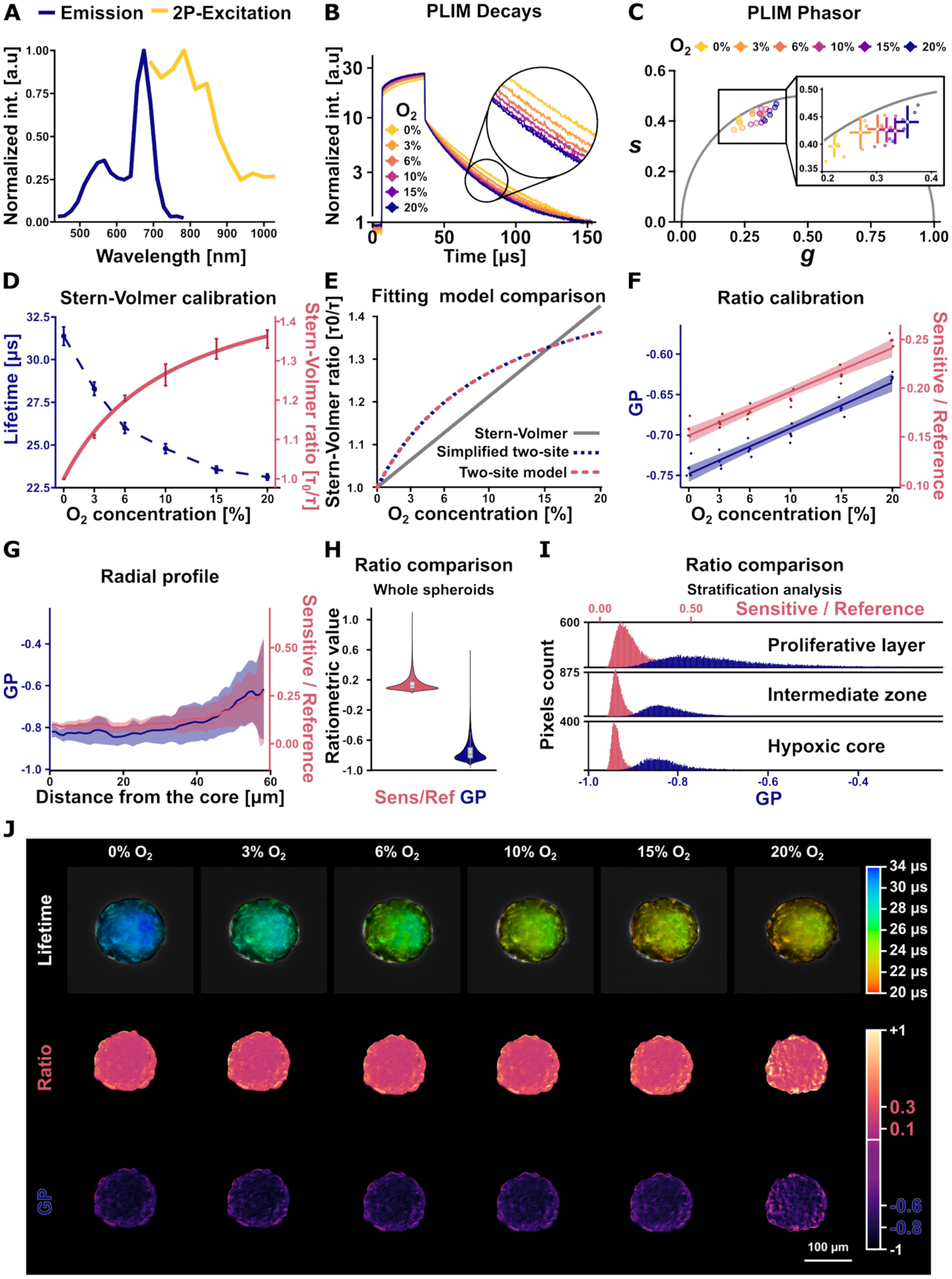
Evaluation of 20% TPP nanosensor as O_2_ probe in CAFs. (A) 2P excitation and emission spectra of 20% TPP nanoparticles in live CAF cells. (B) Global phosphorescence lifetime decays of CAFs fixed spheroids with varying oxygen concentration, two-points normalized. (C) PLIM Phasor of fixed CAFs spheroids (500 cells per spheroid) stained with 20% TPP nanoparticles, each dot represents one spheroid, crosses represent mean ± standard deviation. (D) Phosphorescence lifetime and Stern-Volmer relationship of fixed CAFs spheroids (500 cells per spheroid) stained with 20% TPP nanoparticles (20 µg/mL), O_2_ from 0 to 20%. (E) Comparison of linear fitting, two-site simplified Stern-Volmer model and two-site Stern-Volmer model shows that the full two-site model is indistinguishable from the simplified model. Fitting results are reported in supplementary table ST5. (F) Calibration using ratiometric or GP approach on fixed CAFs spheroids (500 cells per spheroid) stained with 20% TPP nanoparticles, O_2_ from 0 to 20%. (G) Example of radial profile of a CAFs spheroid stained with 20%TPP nanoparticles at 0% oxygen, comparison of ratiometric or GP approach. (H) Pixel distribution of GP and ratio in fixed CAFs spheroid at 0% Oxygen. (I) Pixel distribution of GP and ratio (sens/ref) fixed CAFs spheroid at 0% Oxygen per stratification layer. (J) Representative image of Lifetime, Ratio and GP images of CAFs spheroids at varying O_2_ concentration. GP is calculated as (I_ref_-I_sens_)/(I_ref_+I_sens_) while ratio is calculated as I_ref_/I_sens_, both indicators increase with increased oxygenation.

#### Application of TPP-nanosensor in multiplexed optical metabolic imaging, linking matrix remodeling and cancer-associated fibroblast 3D invasion

Hypoxia plays a recognised role in cancer cell microenvironment and invasion: the inner part of solid tumours is most frequently low in O_2_, which triggers adaptive cellular responses, such as activation of the HIF-1/2a, PI3K-Akt-mTOR and NF-kB pathways [119], [120], [121]. This leads to cell adaptation in various forms of the energy production, including anaerobic and aerobic forms of glycolysis, pentose phosphate pathway and glutaminolysis pathways [122], [123], [124], [125], resulting in increased proliferation, migration and angiogenesis. CAFs belong to a broad family of stromal cells found in the tumour microenvironment (TME) [126], producing most of the extracellular components. In addition, they secrete multiple signalling molecules such as growth factors and cytokines, actively reprogramming the metabolism of the TME, ultimately contributing to the epithelial-mesenchymal transition and the secretion of tumour growth factor TGF-b [20], [127], [128]. As major contributors to the ECM shaping of the TME, CAFs produce collagen, fibronectin and hyaluronan, directly affecting matrix stiffening associated with more malignant and invasive phenotypes [129], [130], [131], [132], [133].

Multicellular spheroids represent an attractive 3D model for invasion and angiogenesis as they can be embedded in an ECM-like matrix, to subsequently grow spindle-shaped protrusions [134], [135]. Upon such embedding we observed that two phenomena can occur: adhesion and invasion. Adhesion (followed by radial migration) happens when the spheroid embedded in the matrix is close enough to the bottom of the plate or is plated directly on a functionalized surface and starts to adhere to the rigid substrate; such phenomenon is usually directional towards the bottom of the dish and proceeds radially in 2D [136], [137], [138]. In contrast, invasion includes either cell migration or cell growth in the matrix in all directions [139], [140], [141]. However, such distinction is not frequently reported as the invasion measured by brightfield and widefield microscopies cannot discriminate whether the spheroid adheres to the plate, invades the surrounding matrix or whether there is a combination of both phenomena. We stress that it is important to distinguish these biologically distinct phenomena [142], [143].

To investigate the effect of ECM stiffness and glucose availability on metabolic heterogeneity in this cancer invasion model, we aimed at multiplexed live imaging pipeline to measure mitochondrial oxygenation, mitochondrial polarisation, cell redox state and matrix invasion (Fig 5A). To do this, we prepared CAF spheroids pre-stained with 20% TPP nanoparticles and embedded them into collagen type I matrix. The spreading cell spindles were visible 24 h post-embedding and continued to grow over time, they were then counterstained with TMRM for FLIM-based imaging of mitochondrial membrane potential [58] at 24, 48 and 72 h time points. By using different excitation sources and detection windows in 2P-FLIM, we detected live cell autofluorescence produced by the metabolic cofactor NAD(P)H, indicating glycolytic activity [144]. Before adding TMRM to the imaging media, it was also possible to acquire autofluorescence lifetimes from flavins (FAD, FMN) to complement imaging data produced from NAD(P)H [145]. This would not be possible after TMRM addition as their signal would substantially overlap. Finally, we have added the second harmonic generation (SHG) imaging, a non-linear optical phenomenon detecting symmetric structures such as collagen, myosin and tubulin [54]. In our experiments, higher SHG intensity indicates the maturation of 3D collagen structure.

**Figure 5.**
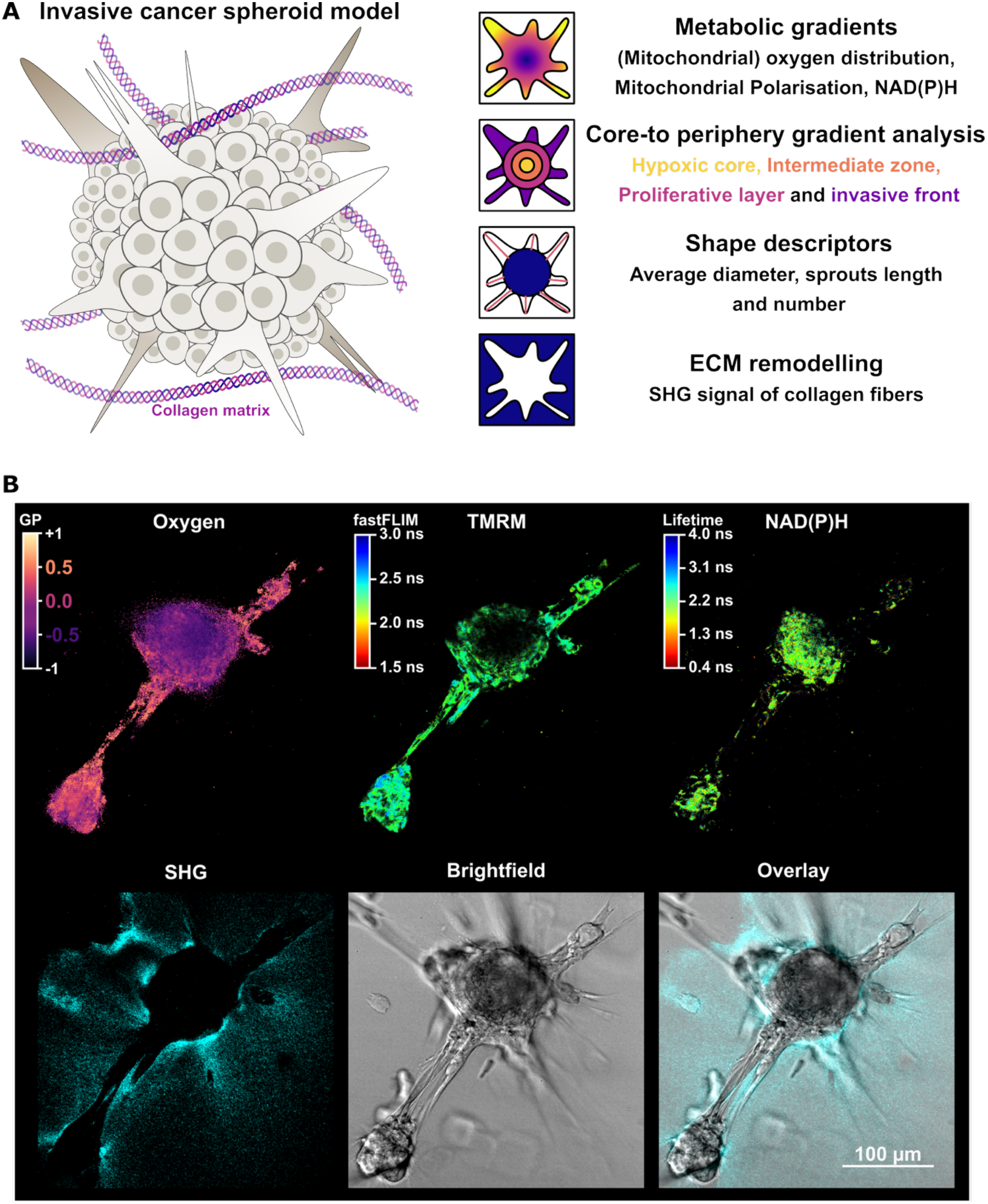
Invasive cancer model, imaging and analysis strategies. (A) Pre-formed CAFs spheroids prestained with 20 µg/mL 20%TPP nanoparticles and embedded in a collagen I matrix invade the surrounding matrix showing a characteristic sprouting phenotype. Fluorescence microscopy, 1P-FLIM and 2P-FLIM, visualise metabolically distinct areas. Manual segmentation allows for the investigation of O_2_ gradients per layer. Shape descriptors are used to investigate growth and invasiveness. Second harmonic generation (SHG) imaging is used to investigate ECM remodelling. (Spheroid illustration was made starting from BIOART-00017, NIAID Visual & Medical Arts, Generic Cells, NIAID NIH BIOART Source: bioart.niaid.nih.gov/bioart/17. Creator Ryan Kissinger) (B) Representative images of a CAFs spheroid embedded in a collagen-based matrix after 48 h of invasion experiment in high stiffness and high glucose media: GP ratio O_2_ imaging (I_ref_-I_sens_/I_ref_+I_sens_, higher values indicate higher O_2_), TMRM-FLIM (shorter lifetime indicates higher MMP), NAD(P)H-FLIM, collagen distribution (SHG) and transmission light (TMRM, ex 552 nm, em 570-590 nm; NAD(P)H, ex 790 nm, em 415-475 nm; 20%TPP NPs, ex 614 nm, em 670-690, 730-790 nm; Collagen, ex 800 nm, em 395-405 nm).

To demonstrate compatibility of our multiplexed imaging approach with widely available microscopy platforms, we measured mitochondrial oxygenation with the ratiometric GP approach. Since spheroids can replicate the hypoxic core formation, we performed a multi-layered analysis of the O_2_ images (Fig S20). Thus, we segmented the spindle-like protrusions (invasive front) and the main body of the spheroid, divided into 3 concentric areas designated as “hypoxic core”, “intermediate zone” and “proliferative layer “. This stratified approach allows to discriminate and quantify changes in oxygenation of the selected cell populations in the spheroid (Fig 6A), representative of the metabolic stratification expected in cancer spheroid models [59], [146]. Brightfield images were collected to measure length, number of protrusions and average diameter of the spheroid body to assess invasiveness and growth. The presented imaging pipeline and examples of typical optimised image outputs are shown in Fig 5B. Hardware requirements and software settings have to be properly tuned to multiplex all these measurements. In particular, NIR excitation and phosphorescence detection require sufficient quantum efficiency of the detectors in the 650 -800 nm range. The size of the spheroids is also fundamental as the stratification analysis is possible if the core is properly imaged: imaging large and dense spheroids at the core is difficult, even with 2P excitation, so we suggest to not exceed 500 *μm* in spheroid diameter, with optimal light penetration observed in spheroids with less than 200 *μm* diameter. Compared to our previous studies of spheroids combining O_2_ imaging with NAD(P)H-FLIM and FAD-FLIM [59], [63], we found that the extracellular collagen matrix also increased light scattering and reduced light penetration, showed increased retention of Phenol Red and lowered the image quality with depth, making it difficult to perform analysis of fluorescing specimens intensity but not lifetimes e.g. of NAD(P)H. Attention must be paid to the choice of ECM material: not every polymer or ECM component will generate an SHG signal, and some may exhibit strong autofluorescence hindering the imaging. Considering the 3D structure, z-stack acquisition is preferred but it drastically increases the acquisition time and the labour-intensive image post-processing. As a time-saving strategy for live experiments, we suggest focusing on the equatorial plane of the spheroid where at least one invasive front is also in focus to collect signal from the core and perform the stratification analysis up to the invasive front.

**Figure 6.**
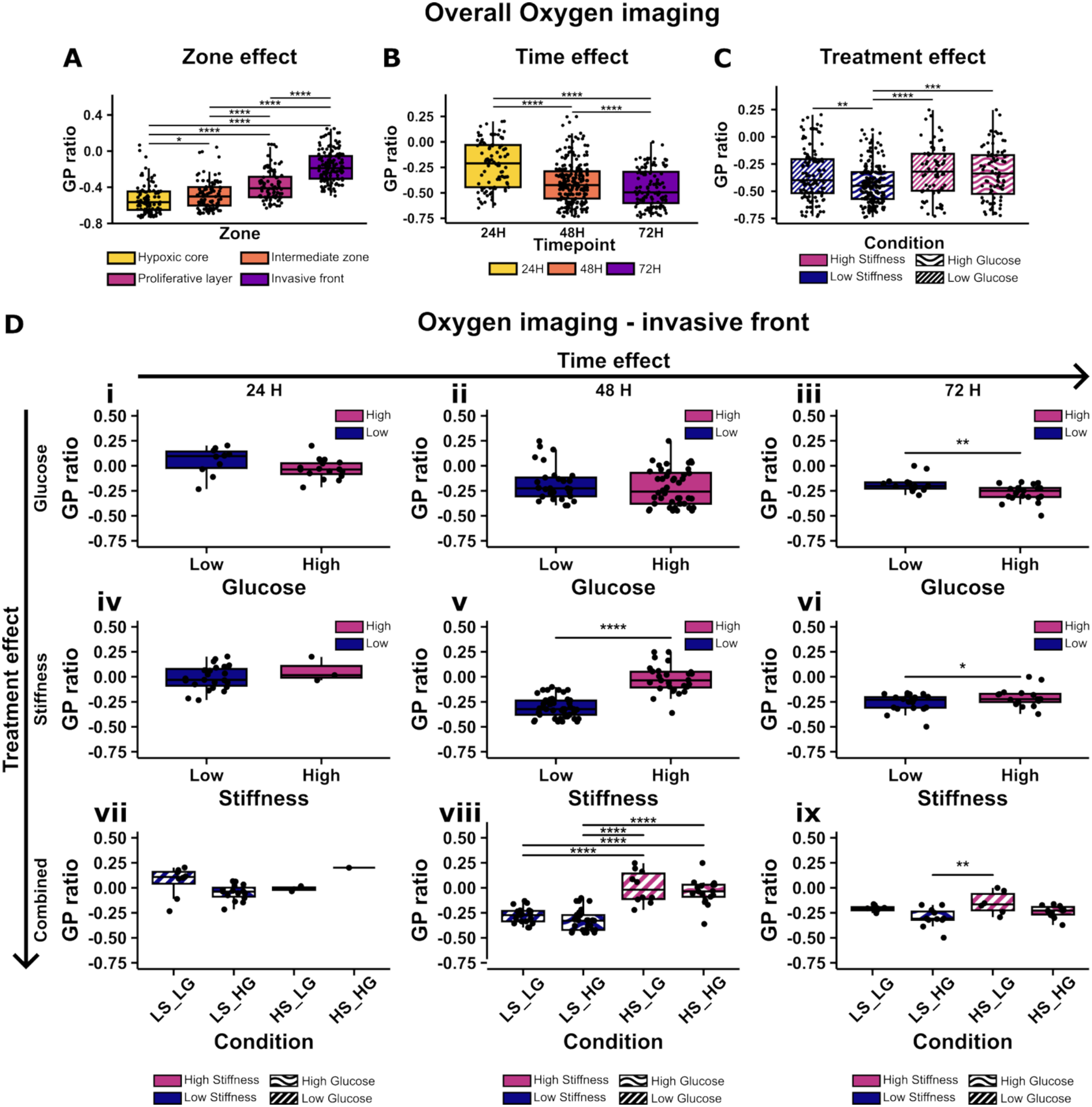
Monitoring oxygenation in invasive cancer model (CAFs). (A) Cell stratification effect on the GP ratio values indicates constant increased oxygenation from the core of the spheroids to the invasive front. (B) Time effect on the overall oxygenation shows hypoxia formation over time. (C) Combined effect of culture condition (high and low stiffness, high and low oxygenation) on overall oxygenation. Lower glucose availability resulted in lower oxygen consumption. (D) Time, isolated and combined effect of glucose and stiffness on the oxygenation at the invasive front. High glucose and low stiffness resulted in increased hypoxia, mainly at 48 and 72 h after invasion started. GP ratio O_2_ imaging is calculated as I_ref_-I_sens_/I_ref_+I_sens_, higher values indicate higher O_2_. LS = low stiffness (3 mg/mL), HS = high stiffness (6 mg/mL), LG = low glucose (0 mM), HG = high glucose (10 mM). The boxplots show the median and IQR, the whiskers indicate 1.5xIQR, pairwise post-hoc t-tests using approximated degrees of freedom, significance levels are represented as follows: * = p-value < 0.05, ** = p-value < 0.01, *** = p-value < 0.001, **** = p-value < 0.0001.

#### Glucose concentration and matrix stiffness are linked to dynamic cell oxygenation gradients in cancer associated fibroblasts 4D invasion

Initial embedding of CAF spheroids in Matrigel failed to recapitulate an invasive phenotype (data not shown). As demonstrated by Calvo and colleagues [147], CAFs require sufficient stiffness to activate YAP transcription factors and promote matrix stiffening, angiogenesis and invasion in a positive feedback loop. We therefore embedded the spheroids in collagen I prepared with two different concentrations, 3 mg/ml (‘low’) as demonstrated to be sufficient to recapitulate the invasive phenotype in different cancer cell types [21], [141], [148], [149], [150], and 6 mg/ml (‘high’) to model a stiffer environment. Considering the metabolic and nutrient requirements of migrating cells [151], [152], we introduced two different conditions by incubating gels with spheroids in either 10 (‘high’) or 0 (‘low’) mM glucose media to investigate their effect on cell metabolism during invasion. We applied our imaging pipeline described above and monitored invasion and metabolism of CAFs spheroids at 24, 48 and 72 h. Surprisingly, we found that oxygenation and mitochondrial polarization showed different spatial patterns: oxygenation decreased gradually from the invasive front toward the core (Fig. S28A), justifying the need for stratified analysis, whereas mitochondrial polarization remained uniform across the whole spheroid (Fig S28 B). Using the optimised multiplexed pipeline (Fig. 5) we subsequently extracted data on the effects of glucose and initial matrix stiffness on CAF oxygenation (Fig. 6, S22 – S25), mitochondrial polarisation ΔΨ*_m_* (Fig. S21A, S26, S27), cell redox (Fig. S21B), collagen / ECM organisation with SHG (Fig. S21C) in addition to the analysis of spheroid spreading by transmission light microscopy (Fig. S21D).

##### Overall oxygen readouts over time, zone, and treatment

We used a linear mixed effect model to investigate the effect of time after embedding, glucose availability, stiffness, and the combination of glucose and stiffness on the oxygenation multiplexed with ΔΨ*_m_*, NAD(P)H and SHG. The oxygenation analysis was carried out more in depth by separating the different regions using the stratification approach (Fig. S20). Fig 6A demonstrates that the stratification analysis helped to quantify substantial differences in cell oxygenation from the hypoxic core to the invasive front. Such level of detail would not be possible by measuring oxygenation with electrodes, solid-state optical sensors or without selecting the appropriate ROIs (Fig S22 -S23). Overall, the time of spreading showed an effect on oxygenation as the spheroids became more hypoxic over time (Fig 6B). The combination of high glucose and low stiffness also resulted in increased hypoxia (Fig 6C), supported by significant mitochondrial hyperpolarisation (Fig S21A ii) but not increased oxidative phosphorylation detected by NAD(P)H lifetime (Fig S21B ii).

##### Stratification analysis of oxygenation

The detailed stratification analysis of oxygenation revealed that time of invasion, availability of glucose and stiffness of ECM play major role in oxygenation of the hypoxic core, intermediate zone and proliferative layer at the early stages (24 and 48 h, Fig. S22 -S24) while their effects at the invasive front were mainly observed at 48 and 72 h time points (Fig. 6 D). Interestingly, the stiffness effect was different, depending on selected region and time after spheroid embedding: high stiffness significantly affected oxygenation of the core and intermediate zones 24 h after embedding, resulting in higher oxygen consumption (Fig S22 iv, S23 iv), but also resulted in significantly lower oxygen consumption and overall mitochondrial depolarisation at the invasive front later: at 48 and 72 h (Fig. 6 D).

Glucose showed weaker but a more interesting effect, as the high glucose media was frequently associated with increased oxygen consumption. In particular, in the whole spheroid the glucose effect was observed at an early stage (24 h) and dissipated already at 48 h (Fig S22 -S23). The same increased oxygen consumption was observed at the invasive front but only after 72 h (Fig. 6 D). This analysis suggests that the stratification analysis would be less relevant to study the glucose effect, or that it could be simplified by avoiding separation of the signal from the spheroid main body.

##### NAD(P)H, TMRM and ECM related readouts

As spheroids develop hypoxia over time (Fig 6B), NAD(P)H lifetimes became longer suggesting increased oxidative phosphorylation despite the potential nutrient depletion (Fig S21B i). However, this was not reflected by mitochondrial polarisation which increased over time (Fig. S21A i). It has been previously demonstrated that activation and migration of CAFs under starvation conditions driven by the biochemical cues produced by the cancer cells, resulted in longer NAD(P)H lifetime [153], suggesting that observed longer NAD(P)H lifetimes were also due to their migration-related activation in our 3D culture. ECM remodelling over time showed a progressive SHG signal decrease (Fig. S21C i) often occurring with matrix remodelling promoting tumour invasion [154], [155]. Interestingly, it was also mainly accelerated by the glucose starvation conditions (Fig. S21C ii), when the number of invasive protrusions peaked at 48 h and then stabilized at 72 h (Fig. S21D iii), probably due to the depletion of key nutrients required for ECM biosynthesis and in accordance with the oxidative metabolism shift.

##### Model refinements and expandability of the pipeline

The reduced oxygen consumption rate in glucose starvation media was already observed in 2D cancer cells [156]. Previous study by Druzhkova et al [53] also demonstrated that the interaction of human cervical carcinoma HeLa cancer cells and human skin fibroblasts could result in opposite metabolic shifts between the two cell lines, prompting for the future investigation of these phenomena using our developed pipeline. With the recent research highlighting the need of using correctly matching tumour and associated fibroblasts [157] a more appropriate experimental setup would require using e.g. human colorectal cancer cells for our used CAFs line. Moreover, intracellular and extracellular acidification and H_2_O_2_ production could be included in our imaging pipeline in place of TMRM to integrate the information of mitochondrial polarisation with acidification. It has been also demonstrated that activated fibroblasts limit cancer cells migration in 2D, supporting the added value of co-culturing cancer cells and fibroblasts and advancing to a 3D spheroid model [158]. While our presented multiplexed imaging of CAF spheroids in 3D includes a minimal set of key assays required for assessing cell bioenergetics [159], i.e. O_2_ imaging with analysis of mitochondrial membrane potential, the NAD(P)H-FLIM shows an added complementary value, as with our previous study on small intestinal organoids [80]. Indeed, the presented pipeline can be further expanded or modified with e.g. adding imaging of flavin autofluorescence, imaging of extracellular pH, ROS, lipids and correlative endpoint analyses using immunofluorescence, ATP or -omics approaches [103], [144], [160].

The presented stratification approach combined with our multiplexing strategy demonstrates that NAD(P)H, mitochondrial polarisation, oxygenation and matrix remodelling are not sufficient to draw conclusions on cellular metabolic shift when used separately, but the spatiotemporal organisation and the combination of the imaging redouts are required to depict a more complex scenario recapitulating collective cancer cell 3D migration phenomenon.

##### Limitations

The experimental design included two glucose conditions, two collagen concentration, three time points and an immortalized CAFs line. General conclusion on CAFs metabolism during matrix invasion would therefore exceed the available evidence. However, we demonstrated how our imaging and analysis pipeline could be used as a general approach to investigate such complex phenomena in 3D in a non-destructive manner. We investigated how media composition and nutrient depletion are fundamental for invasion by varying glucose concentration, but further research prompts for studying additional nutrients such as glutamine and pyruvate. Finally, we also observed collagen concentration strongly affects hypoxia, with a simplified interpretation based on stiffness. However, a further in-depth analysis can help revealing not only the gel concentration but also the porosity and fibrillary density effects on cancer cell invasion.

## Conclusions

Here we present mitochondrial-targeted, O_2_-sensitive nanoparticles for quantifying O_2_ dynamics in 2D and 3D in vitro models. The nanosensors consist of poly(methyl methacrylate) (PMMA) functionalized with triphenylphosphonium (TPP) groups, which helped to achieve mitochondrial targeting. The block polymer for preparation of the nanoparticles is conveniently synthesized via RAFT polymerization technique that enables good control of the amount of TPP groups introduced in the block polymer. Since the selected dyes support for both bulk and imaging-based readouts, the presented nanosensors can report O₂ through both ratiometric and lifetime measurements. We show that generalized polarization can be employed as a normalized, bounded alternative to the raw intensity ratio. Our data indicates that mitochondrial targeting quantification largely depends on experimental setup, imaging acquisition settings, and image analysis approaches, inviting for the double quantification with pixel-wise and object-based algorithms, and the use of linear mixed effect models to enable the generalization of the results across multiple cell lines. These considerations can be applied to organelle-targeting quantification in general, beyond the studies of mitochondrial targeting of nanoparticles.

Our live 4D multiplexed metabolic imaging analysis allowed us to distinguish between the adhesion and invasion phenomena, emphasizing that cancer invasion through the matrix must be viewed separately from the collective cell adhesion. The presented metabolic imaging pipeline integrates multiphoton and single-photon lifetime microscopy with the ratiometric intensity imaging, to assess mitochondrial oxygenation, mitochondrial membrane potential and dynamics, cellular redox state, extracellular matrix remodeling, and invasiveness. The proposed image analysis approach also stratifies observed metabolic phenotypes. Although the current workflow is fully user-supervised, future deep learning models trained on expert-annotated datasets can automate this stratification. Such models will require demonstrated generalization across instruments and help large-scale adoption across broad fields of life sciences. We applied the pipeline to thoroughly investigate the combined effects of culture medium composition, ECM mechanical properties, and cancer-associated fibroblast progression during matrix invasion. The use of the linear mixed effect model helps performing the correct statistical analysis of such complex experiments. Although developed for spheroids, the presented approach is expected to be applicable to any 2D and 3D model with a defined centrosymmetric structure or a stratified spatial distribution.

## Supporting information

Supplementary Information file including figures, tables and supplementary references

## Acknowledgements

We thank L. Malacrida for discussing ratiometric imaging and generalized polarization, M. B. Vaughan for advice on LME models for data analysis, L. Devisscher for sharing HepG2 cells.

## CRediT authorship contribution statement

GF: Conceptualization (lead), Methodology (lead), Software (lead), Validation (lead), Formal analysis (lead), Investigation (lead), Data curation (lead), Writing – original draft (lead), Writing – review & editing (equal), Visualization (lead).

ACD: Conceptualization (supporting), Formal analysis (supporting), Investigation (supporting), Writing – review & editing (supporting), Visualization (supporting).

MS: Methodology (supporting), Formal analysis (supporting), Investigation (supporting), Writing – review & editing (equal), Visualization (supporting).

TB: Conceptualization (supporting), Methodology (supporting), Formal analysis (supporting), Investigation (supporting), Writing – review & editing (supporting). MC: Investigation (supporting), Writing – review & editing (supporting).

AR: Investigation (supporting), Writing – review & editing (supporting). ODW: Resources (supporting), Writing – review & editing (supporting). KSL: Resources (supporting), Writing – review & editing (supporting). JM: Resources (supporting), Writing – review & editing (supporting).

SMB: Conceptualization (supporting), Methodology (supporting), Formal analysis (supporting), Investigation (supporting), Resources (lead), Data curation (lead), Writing – review & editing (equal), Visualization (supporting), Supervision (supporting).

RID: Conceptualization (lead), Methodology (supporting), Formal analysis, Investigation (supporting), Resources (lead), Writing – review & editing (equal), Supervision (lead), Project administration (lead), Funding acquisition (lead).

