## Supplementary Information file including figures, tables and supplementary references for "Mitochondria-targeting O2 nanosensors enable 4D multiplexed optical metabolic imaging of cancer-associated fibroblast invasion"

*to whom the correspondence should be addressed: e-mail: sergey.borisov@tugraz.at; Ruslan.Dmitriev@UGent.be


**Supplementary figures S1-S28**

**Supplementary Tables ST1-ST5**

**Supplementary references**

### Supplementary Data

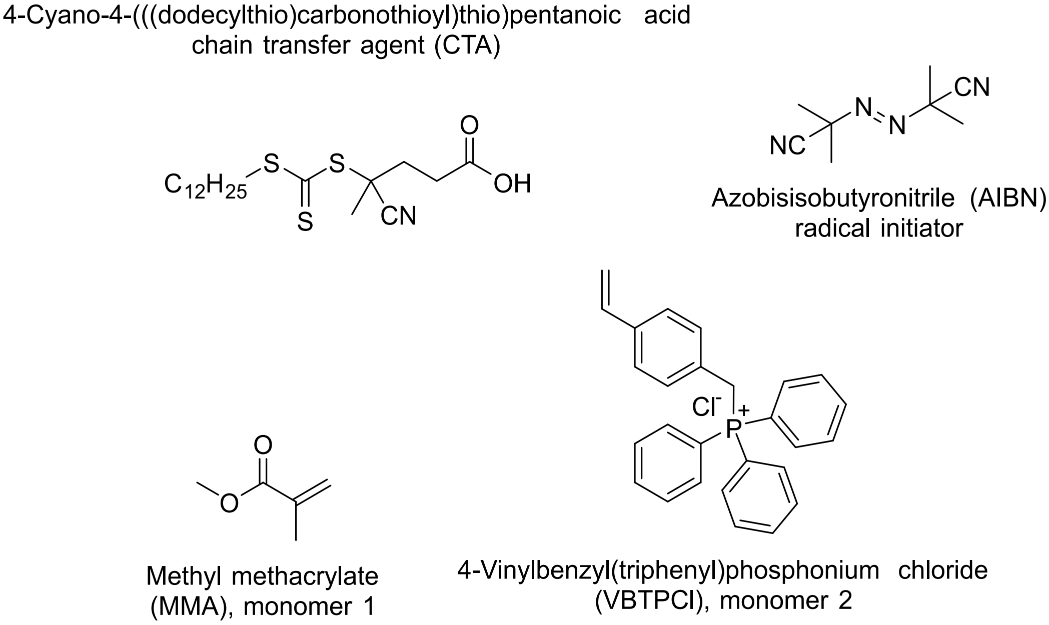


**Figure S1.** Chemical structures of materials used for the polymer preparation. Ratio of reactants used for the RAFT-polymerization: [monomer 1]: [CTA]: [Initiator step 1]: [Initiator step 2]: [monomer 2] - [150]: [1]: [0.2]: [0.2]: [x] with 4, 8, 17 and 38 for x.

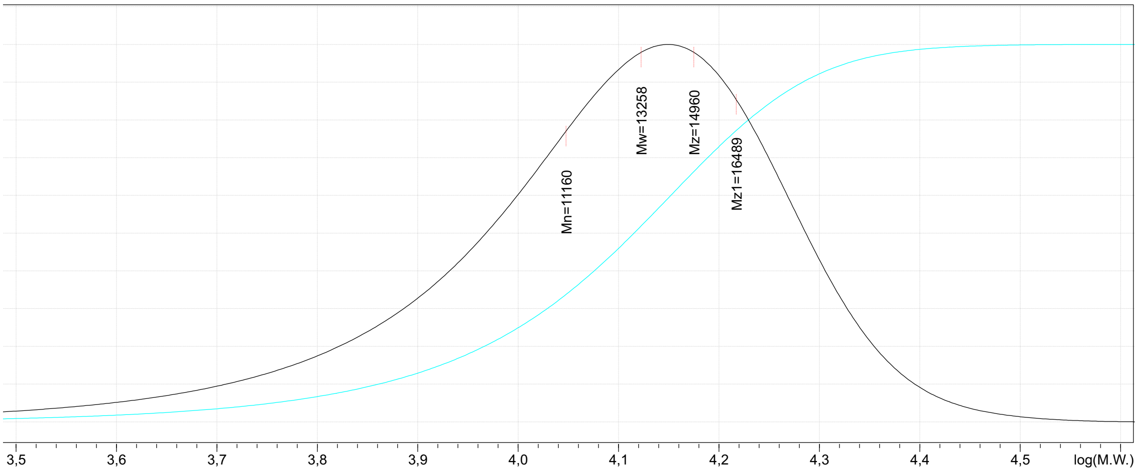


**Figure S2**. Molecular weight distribution of PMMA macroCTA obtained by GPC.

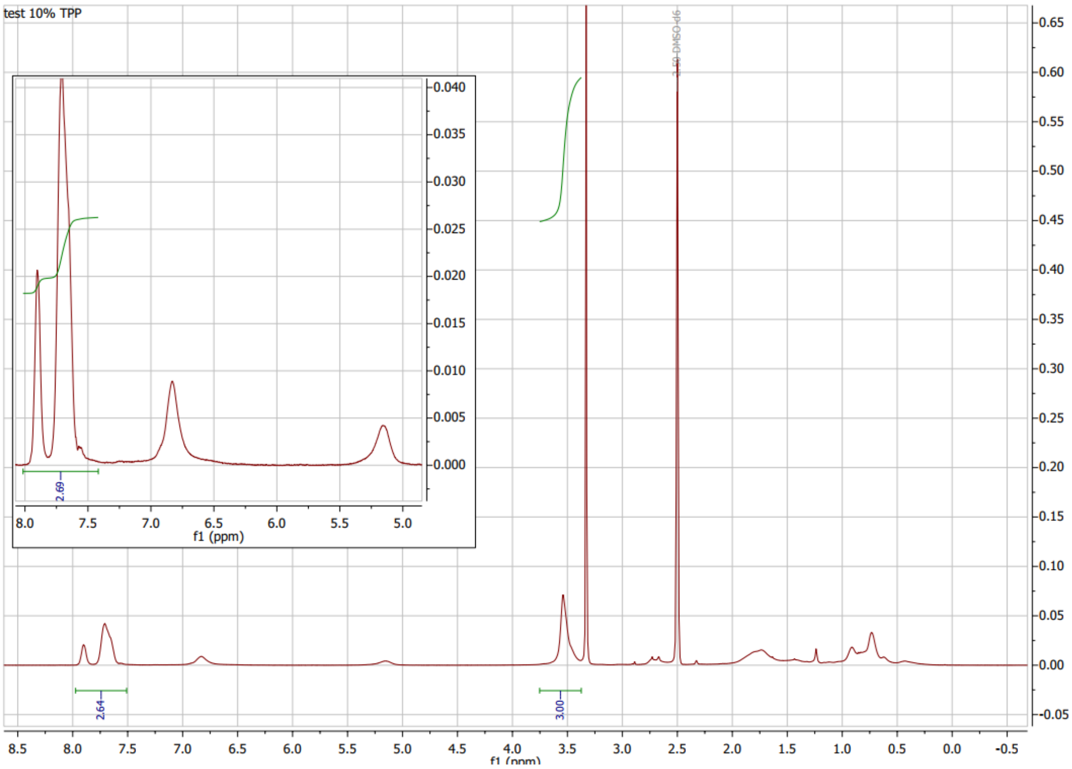



**Figure S3.** $^1H$ NMR spectrum (400 MHz) of the preliminary batch of PMMA-TPP polymer (10 mol% theoretical content of TPP, termed as ‘15% TPP’ in the manuscript) in DMSO-d6.

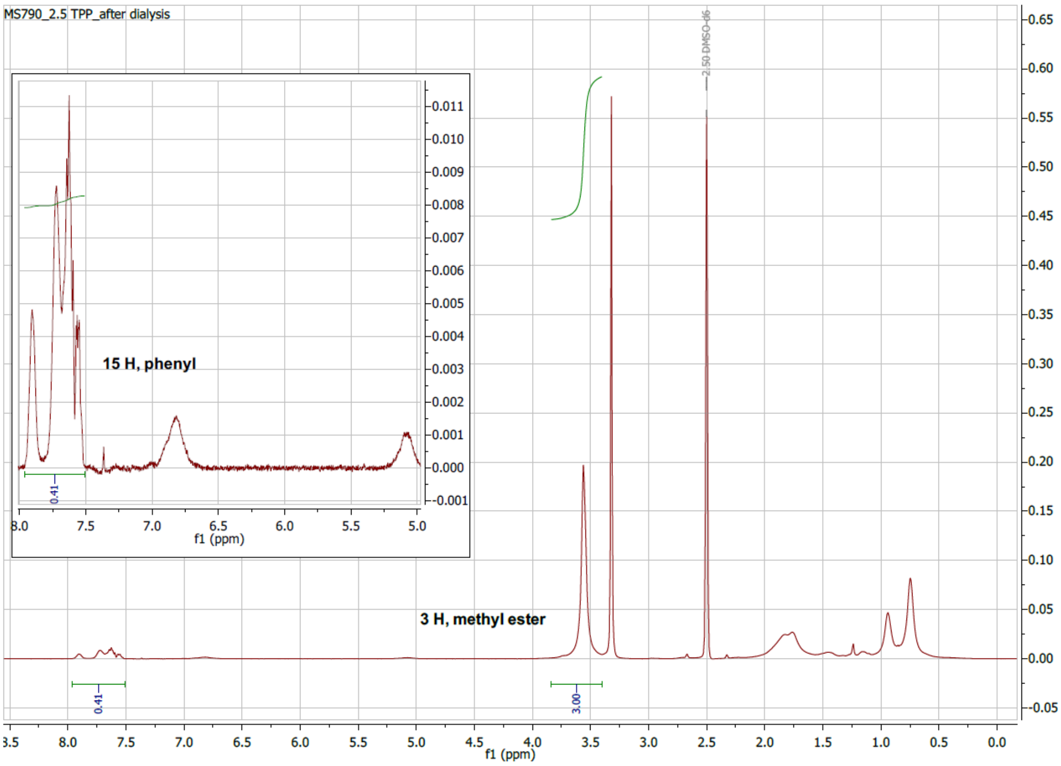



**Figure S4.** $^1H$ NMR spectrum (400 MHz) of PMMA-TPP polymer (2.5mol% theoretical content of TPP) in DMSO-d6.

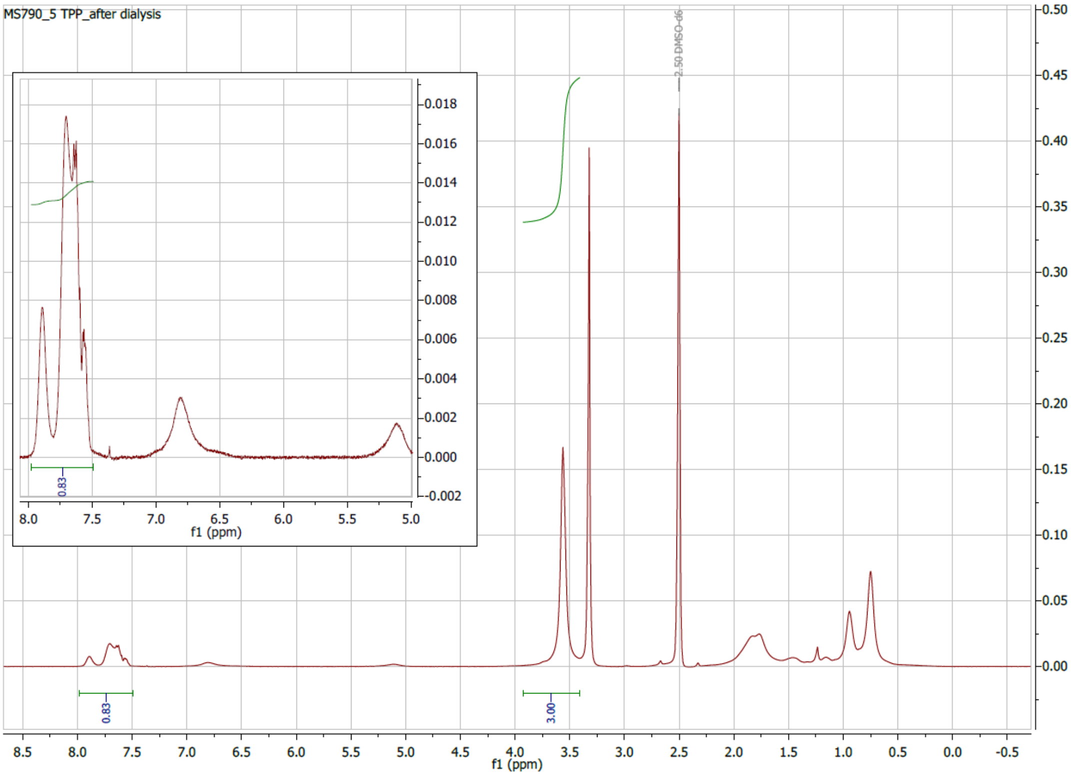


**Figure S5.** $^1H$ NMR spectrum (400 MHz) of PMMA-TPP polymer (5mol% theoretical content of TPP) in DMSO-d6.

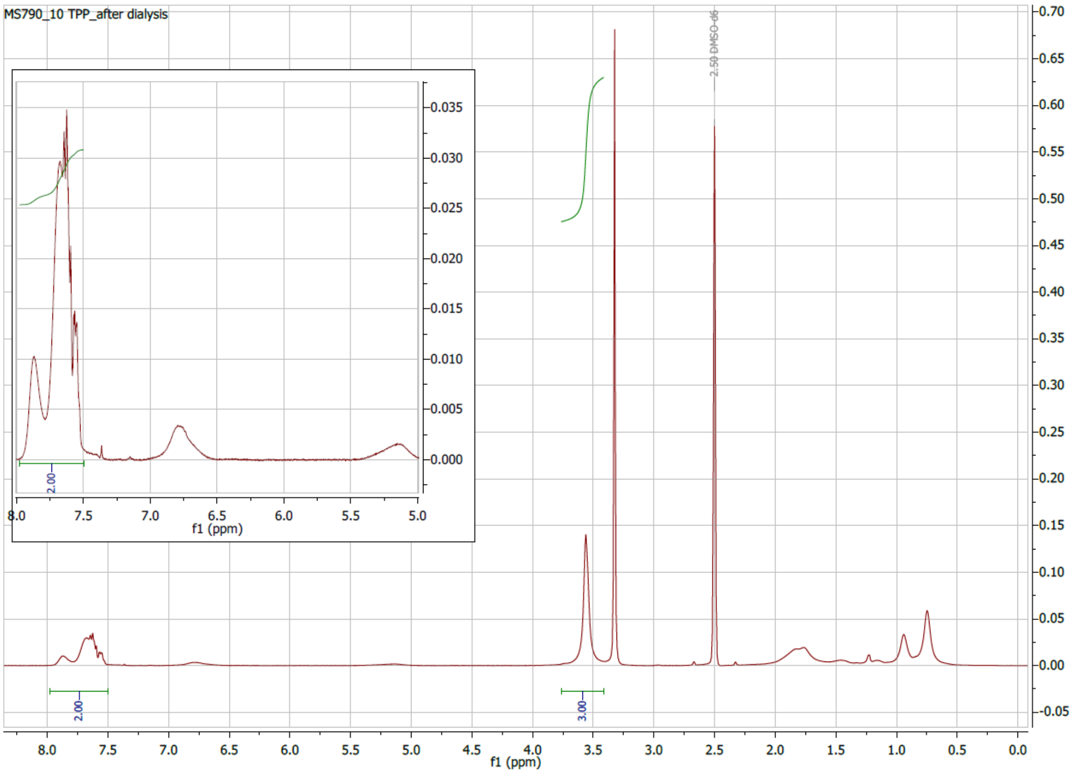


**Figure S6.** $^1H$ NMR spectrum (400 MHz) of PMMA-TPP polymer (10 mol% theoretical content of TPP) in DMSO-d6.

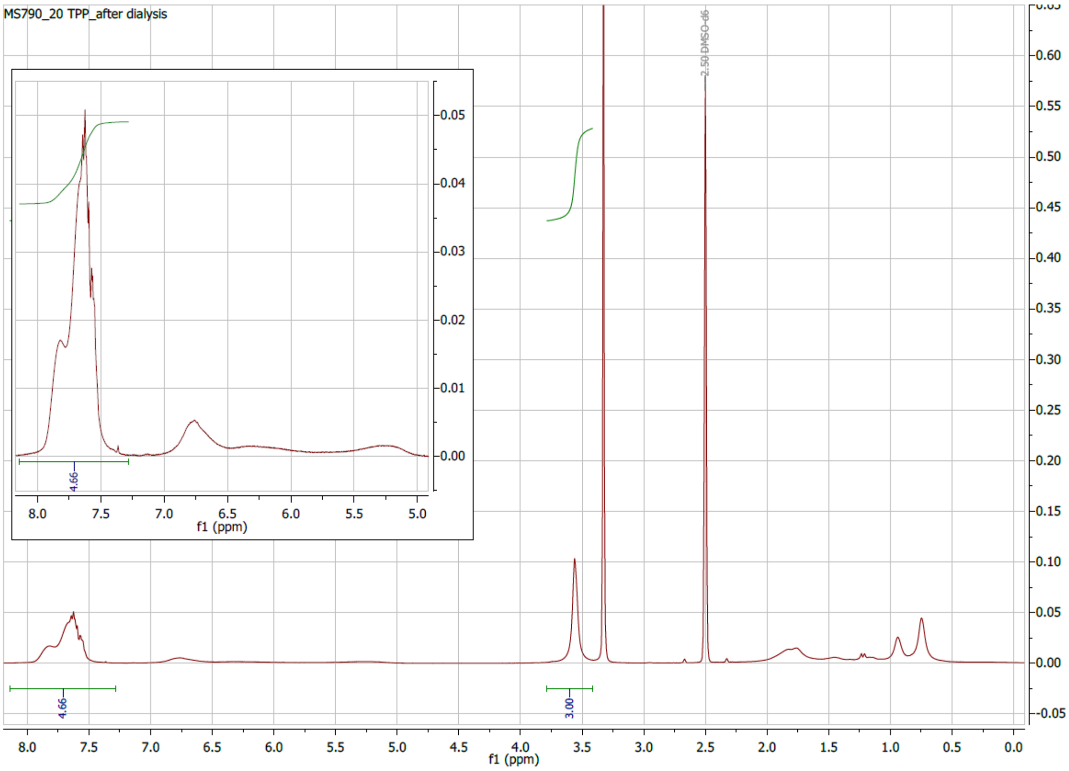


**Figure S7.** $^1H$ NMR spectrum (400 MHz) of PMMA-TPP polymer (20 mol% theoretical content of TPP) in DMSO-d6.

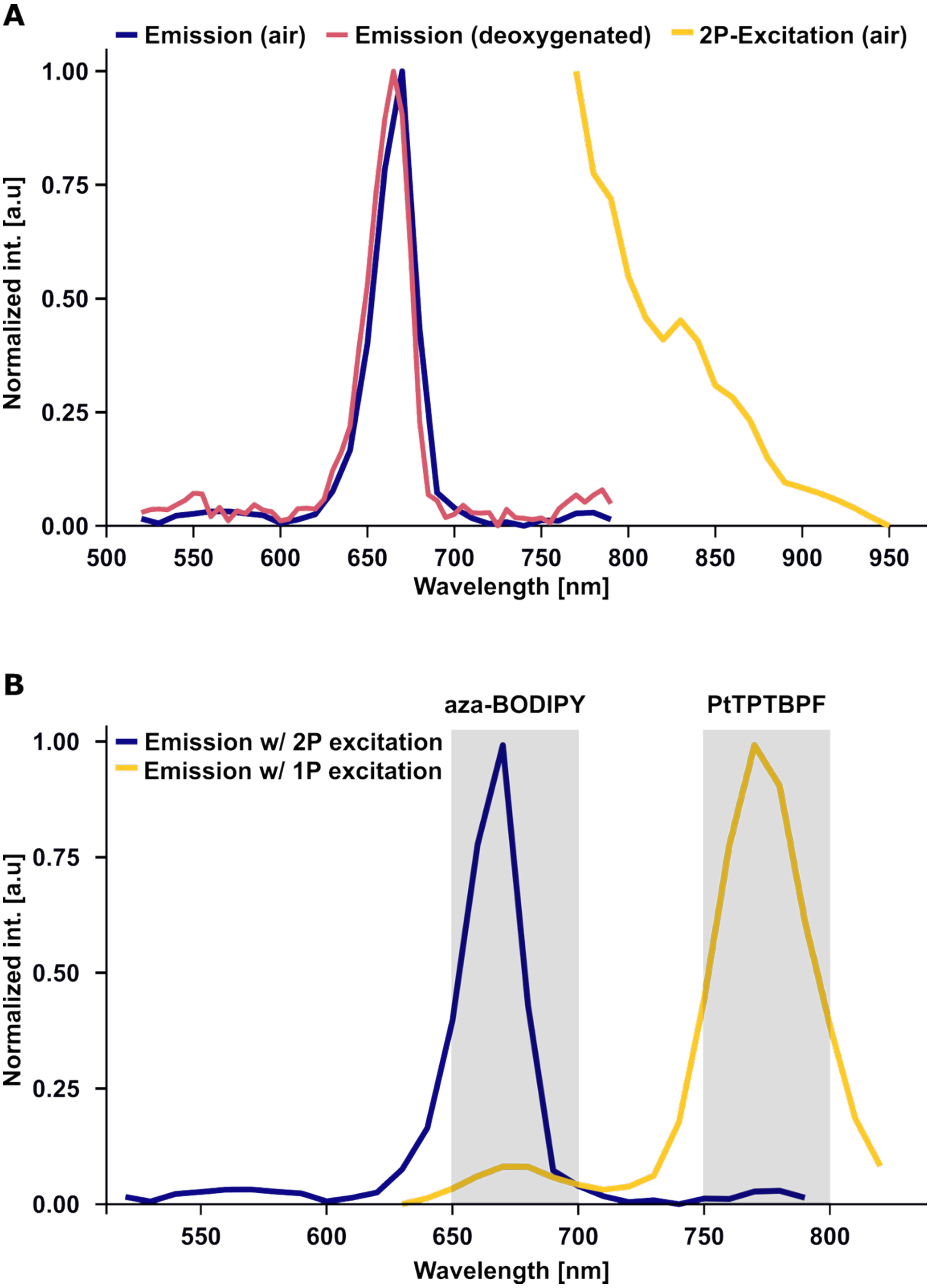


**Figure S8.** 2P excitation and emission properties of the 20% TPP nanosensor in water. 2P Excitation and emission spectra were collected using the Leica Stellaris 8 FALCON Dive microscope as described in Material and Methods. (A) Emission spectrum was collected with 880 nm excitation, 61 µs pixel dwell time and 3.66*3.66 µm pixel size, HC FLUOTAR 25x/0.95 WATER objective and PMT NDD detector. Excitation spectrum was collected with the same settings using HyD NDD detector. Deoxygenation was achieved with added Sodium Sulfite Solution (final conc. 5 mg/mL $Na_2SO_3$, buffered with 5 mg/mL $KH_2PO_4$). (B) Comparison of emission spectra of 20% TPP nanosensor under 1P (614 nm exc., yellow) or 2P (880 nm exc., blue) excitation modes. 1P emission was acquired as in (A) with 7.4*7.4 µm pixel size, 103 µs pixel dwell time and HyD R detector.

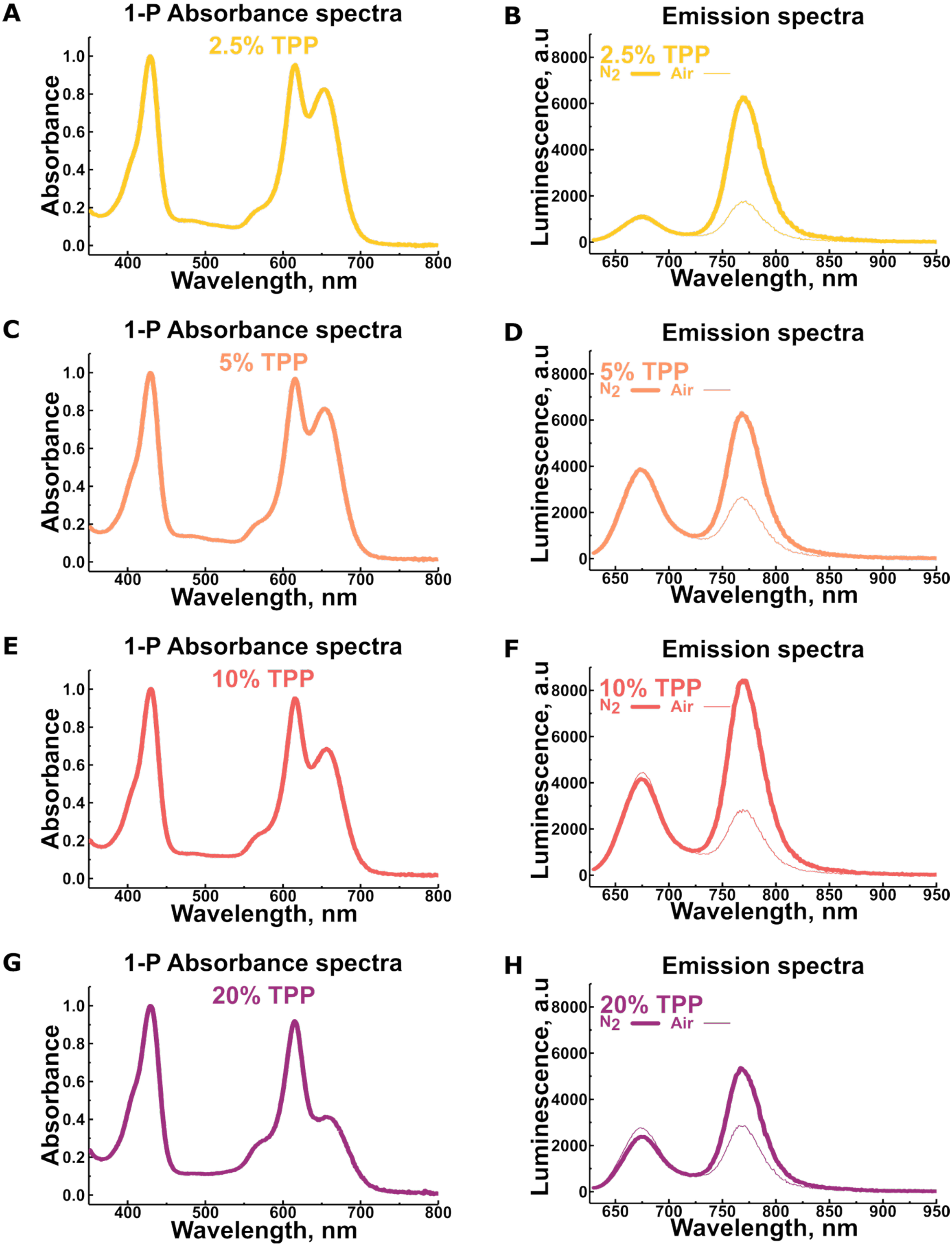



**Figure S9.** (A)(C)(E)(G) 1-P absorption spectra of aqueous dispersions of PMMA-TPP nanoparticles with 2.5%, 5%, 10%, 20% TPP (mol %). The absorption spectra are normalized to the absorbance of the Soret band of the PtTPTBPF. In all cases the nanoparticles nominally contain 1% wt. of PtTPTBPF and 1% wt. of aza-BODIPY dye. (B)(D)(F)(H) Emission spectra of the same nanoparticles in air-saturated and anoxic aqueous dispersions ($\lambda_{exc}$ = 615 nm).

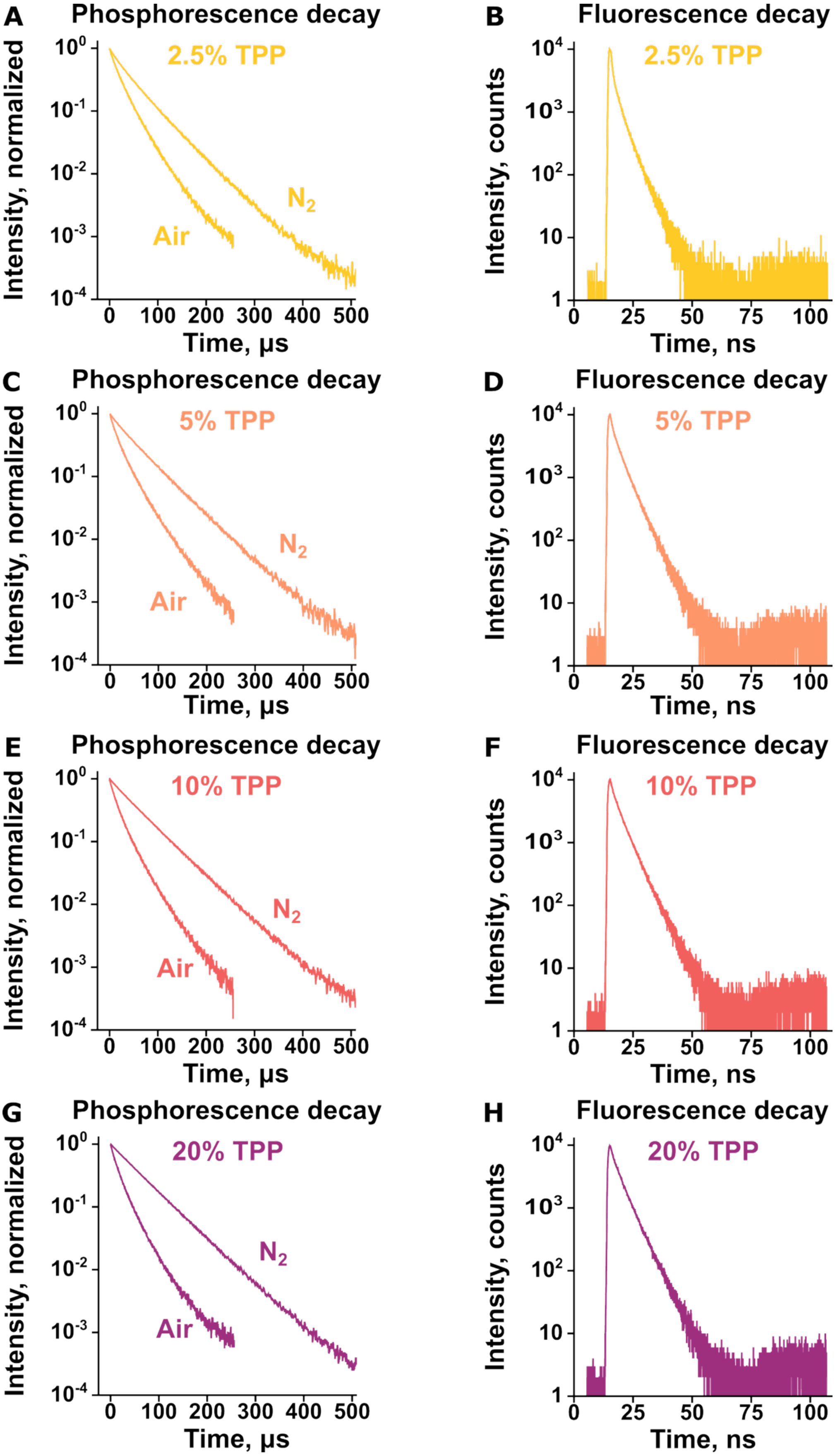


**Figure S10.** (A)(C)(E)(G) Phosphorescent decays of the aqueous dispersion of the 2.5%, 5%, 10%, 20% TPP (mol %) nanoparticles at anoxic and air-saturated conditions ($\lambda_{exc}$ = 456 nm, $\lambda_{em}$ = 769 nm). (B)(D)(F)(H)

Fluorescence decays of the aza-BODIPY dye in nanoparticles with 2.5%, 5%, 10%, 20% TPP (mol %) (λexc = 635 nm, λem = 675 nm; 23 °C, anoxic conditions).

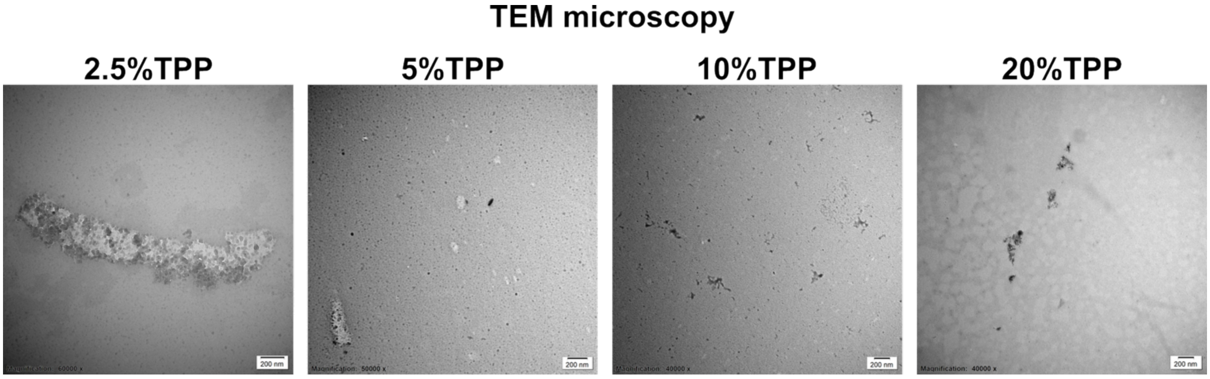


**Figure S11.** Representative TEM images of nanoparticles with different TPP content. Quantification is presented in Fig. 1.

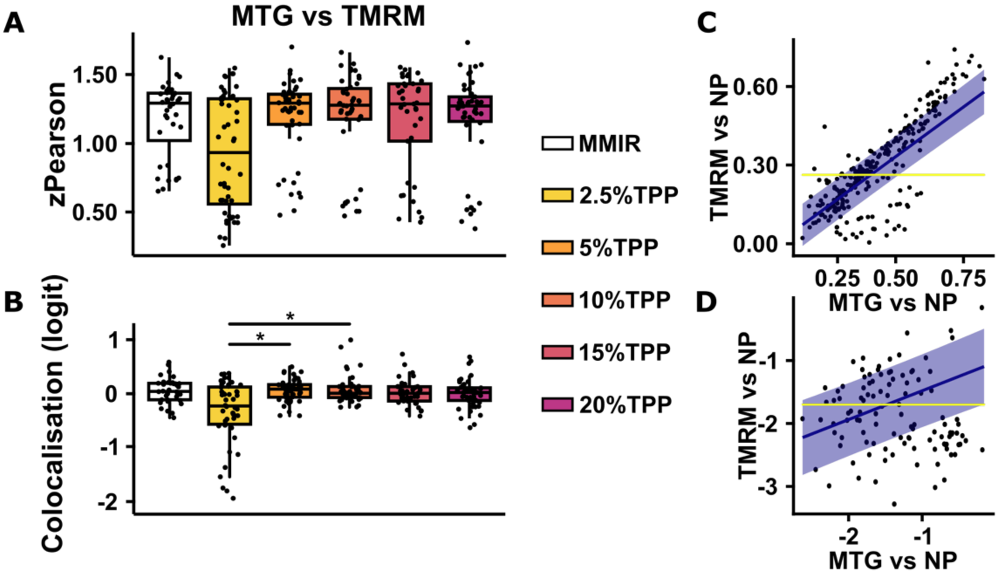


**Figure S12. (**A) LME model of transformed Pearson Correlation Coefficient between MitoTracker Green and TMRM on CAFs, HepG2 and HCT116. The same dataset was analysed with the object-based-approach in (B). No drastic changes were observed in the colocalization indicating that the balance between total and polarized mitochondria remains unaffected upon treatment with 20%TPP nanoparticles. (C) and (D) show the correlation between the colocalization of the NPs with MitoTracker Green and with TMRM indicating the two measurements are not easily predictive of each other. The boxplots show the median and IQR, the whiskers indicate 1.5xIQR, pairwise post-hoc t-tests using approximated degrees of freedom, significance levels are represented as follows: * = p-value < 0.05, each dot represents one image of separate wells. *Note that 15% TPP batch has been prepared separately, see the Materials & Methods for further details.

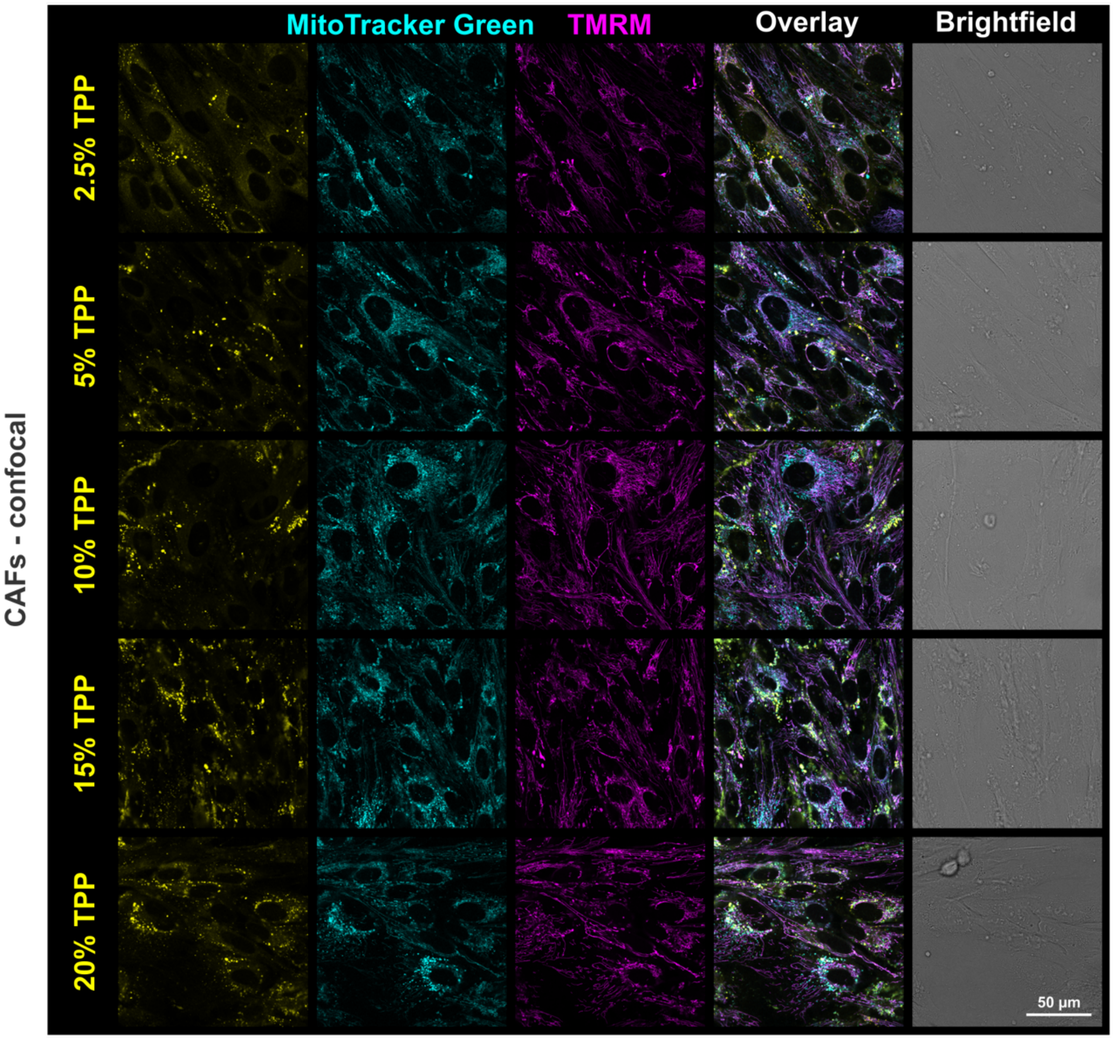


**Figure S13.** Representative confocal microscopy images of CAF cells stained with 2.5% TPP, 5% TPP, 10% TPP, 15% TPP and 20% TPP nanoparticles and co-stained with MitoTracker Green and TMRM. (Yellow = nanoparticles; Cyan = MitoTracker Green; Magenta = TMRM; Grey = Brightfield).

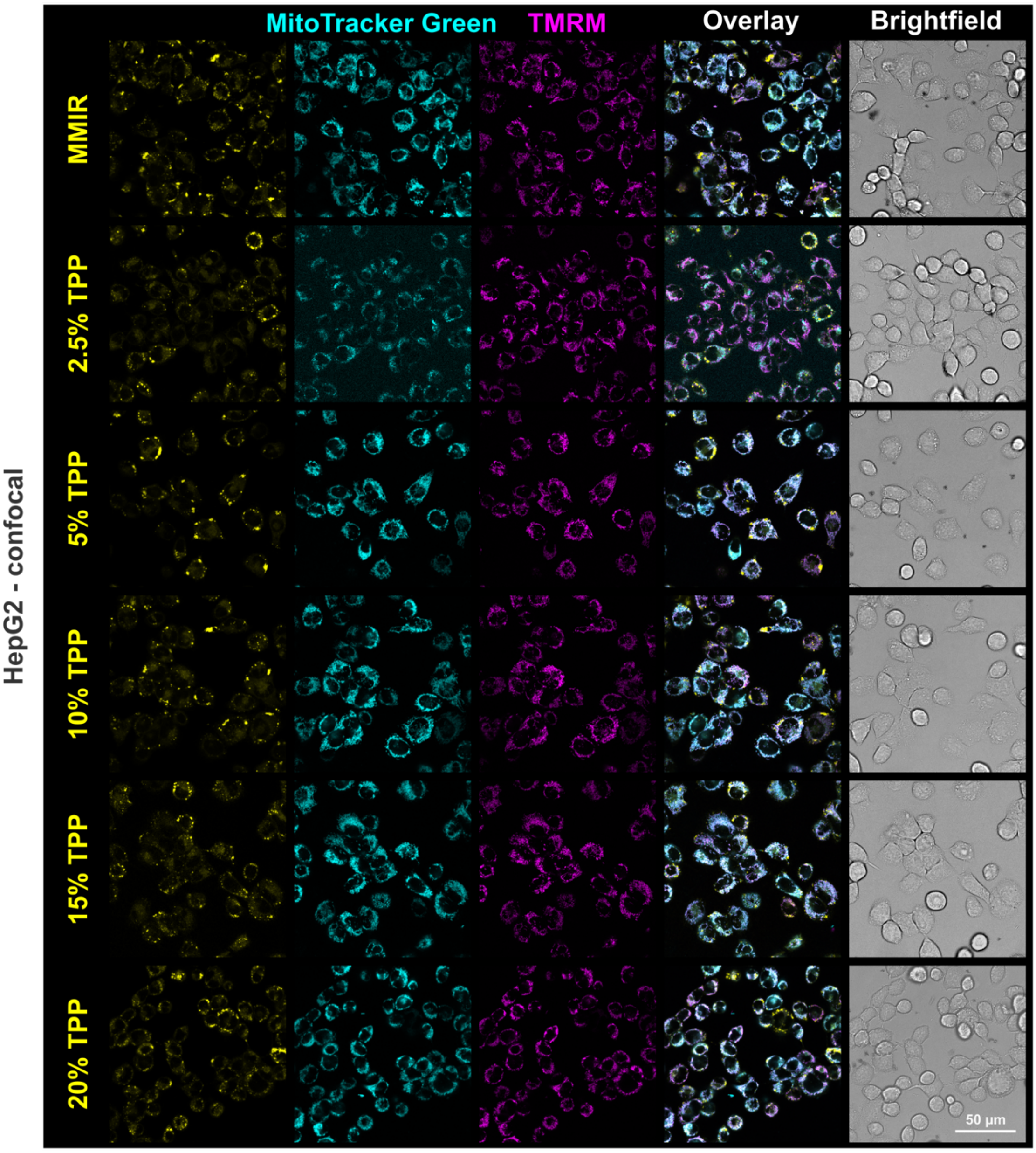



**Figure S14**. Representative images of HepG2 cells stained with 2.5% TPP, 5% TPP, 10% TPP, 15% TPP and 20% TPP nanoparticles costained with MitoTracker Green and TMRM with confocal microscopy. (Yellow = nanoparticles; Cyan = MitoTracker Green; Magenta = TMRM; Grey = Brightfield).

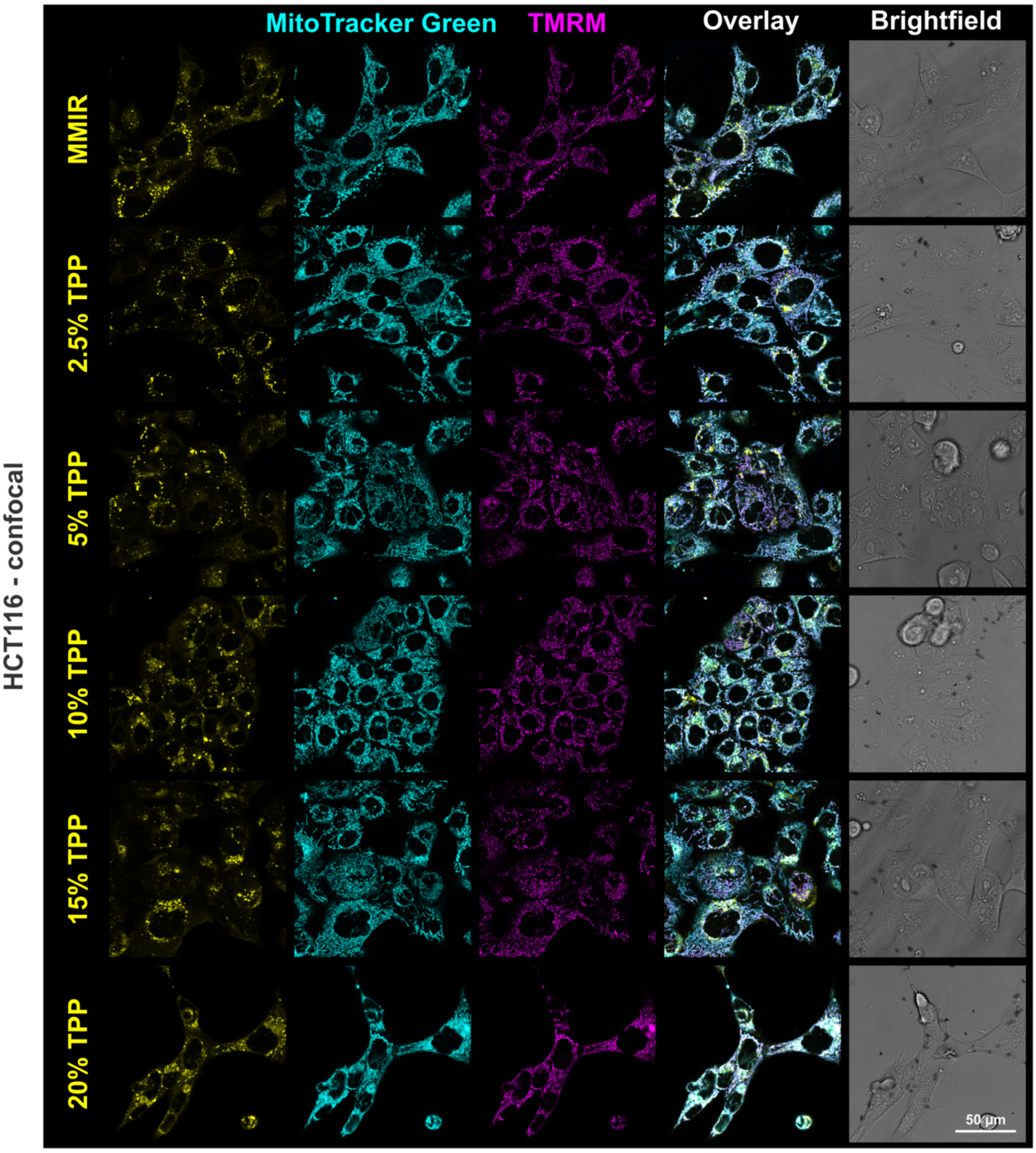


**Figure S15.** Representative images of HCT116 cells stained with 2.5% TPP, 5% TPP, 10% TPP, 15% TPP and 20% TPP nanoparticles costained with MitoTracker Green and TMRM with confocal microscopy. (Yellow = nanoparticles; Cyan = MitoTracker Green; Magenta = TMRM; Grey = Brightfield).

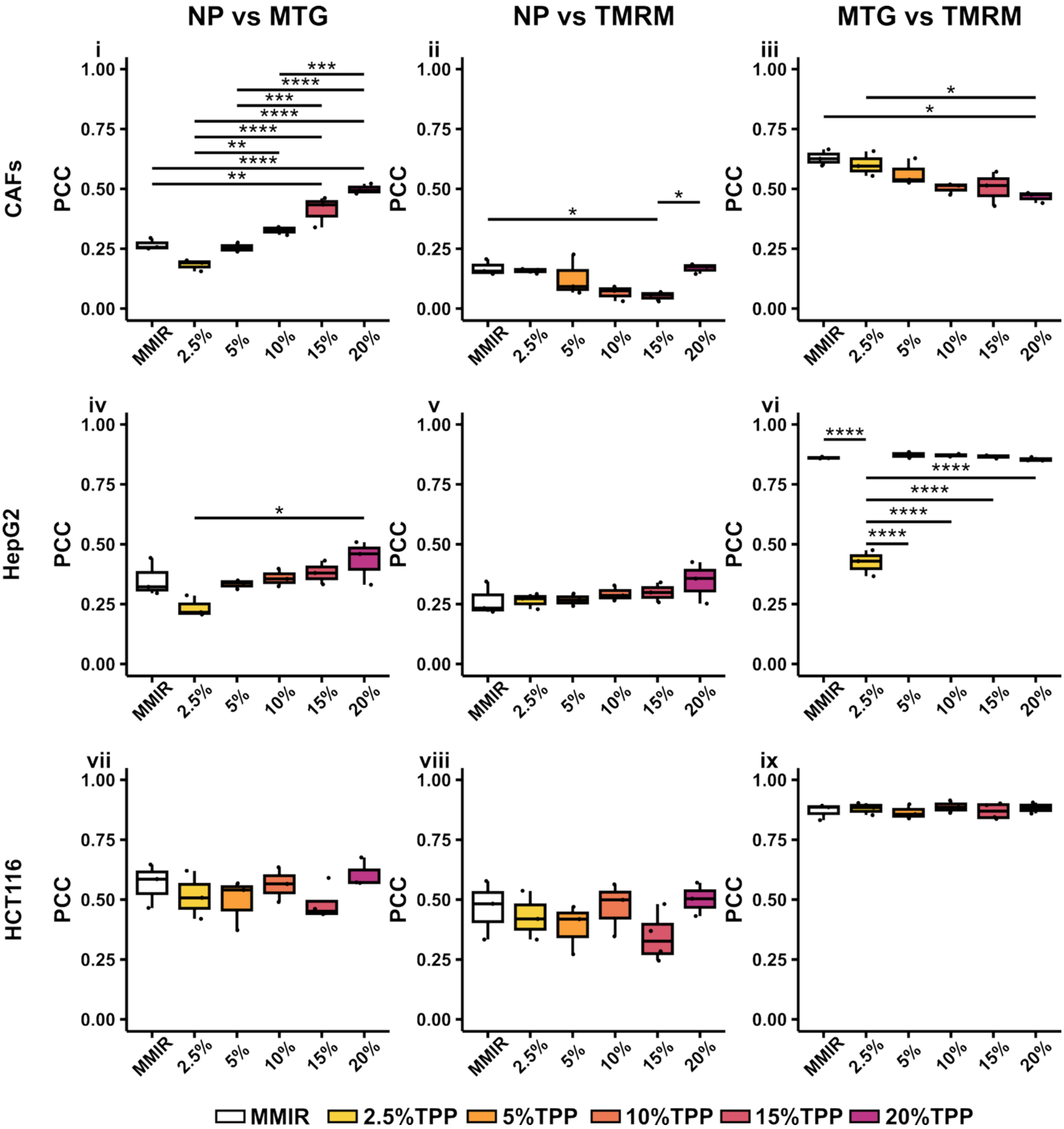


**Figure S16.** Colocalization results assessed with Pearson Correlation Coefficient on CAFs, HepG2 and HCT116 cell lines. The nanoparticles (NP) with 20% TPP show high increase in mitochondrial targeting in CAFs (i), a similar result is observed in HepG2 (iv) but not in HCT116 (vii). Colocalization with TMRM is similar across all nanoparticles although different in absolute numbers (ii, v, viii). Colocalization of MitoTracker with TMRM after treatment with different nanoparticles show no striking difference indicating that the nanoparticles are not strongly affecting the balance between polarized and non-polarized mitochondria (iii, vi, ix). *Note that 15% TPP batch has been prepared separately, see the Materials & Methods for further details.

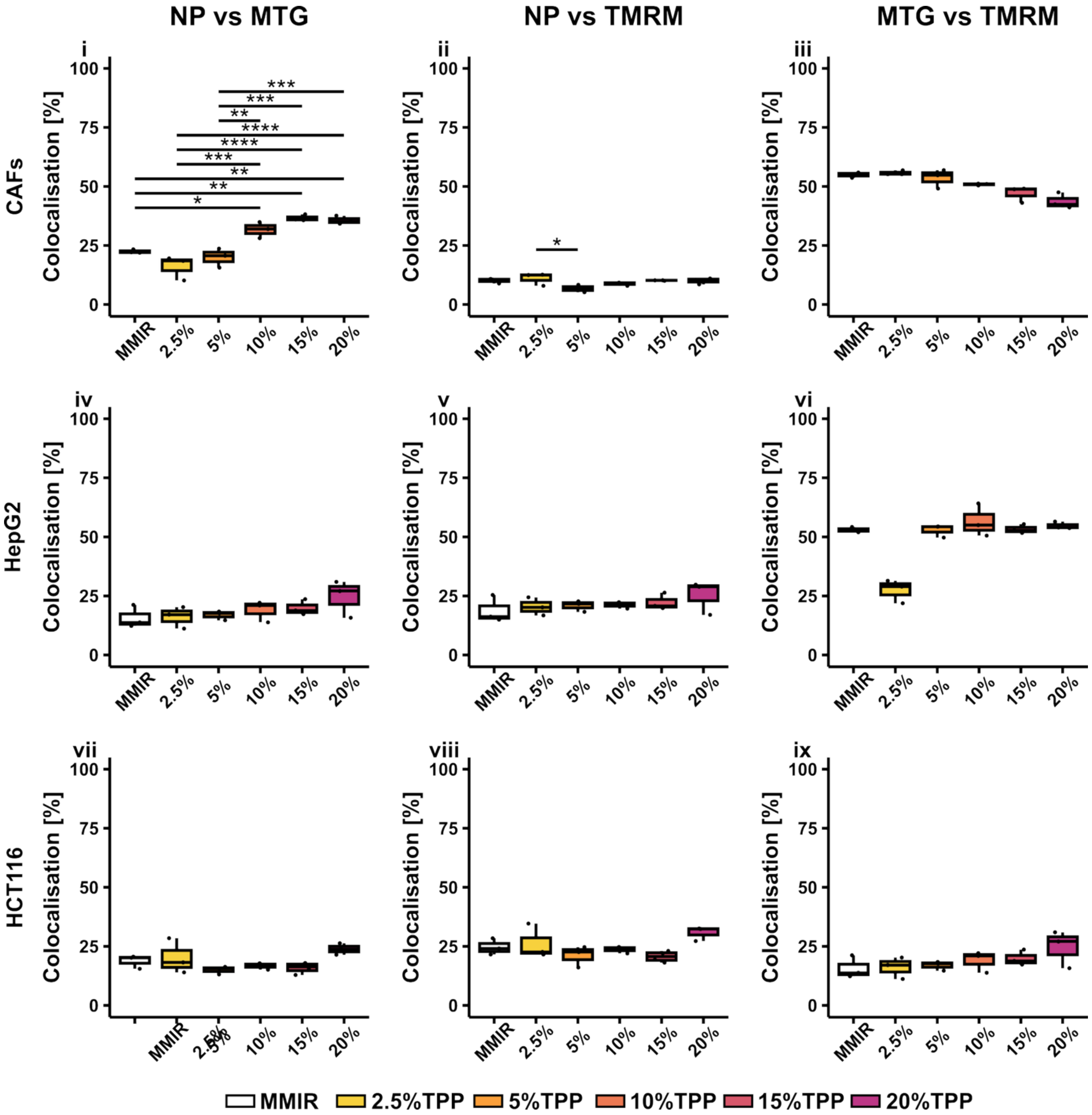



**Figure S17.** Colocalization results assessed with the object-based approach on CAFs, HepG2 and HCT116 cell lines show similar but not equal trends in colocalization of the nanoparticles with MitoTracker Green (i, iv, vii) and TMRM (ii, v, viii) compared to the Pearson Correlation Coefficient (Fig. S15). Colocalization of MitoTracker with TMRM after treatment with different nanoparticles show no striking difference indicating that the nanoparticles are not strongly affecting the balance between polarized and non-polarized mitochondria (iii, vi, ix).

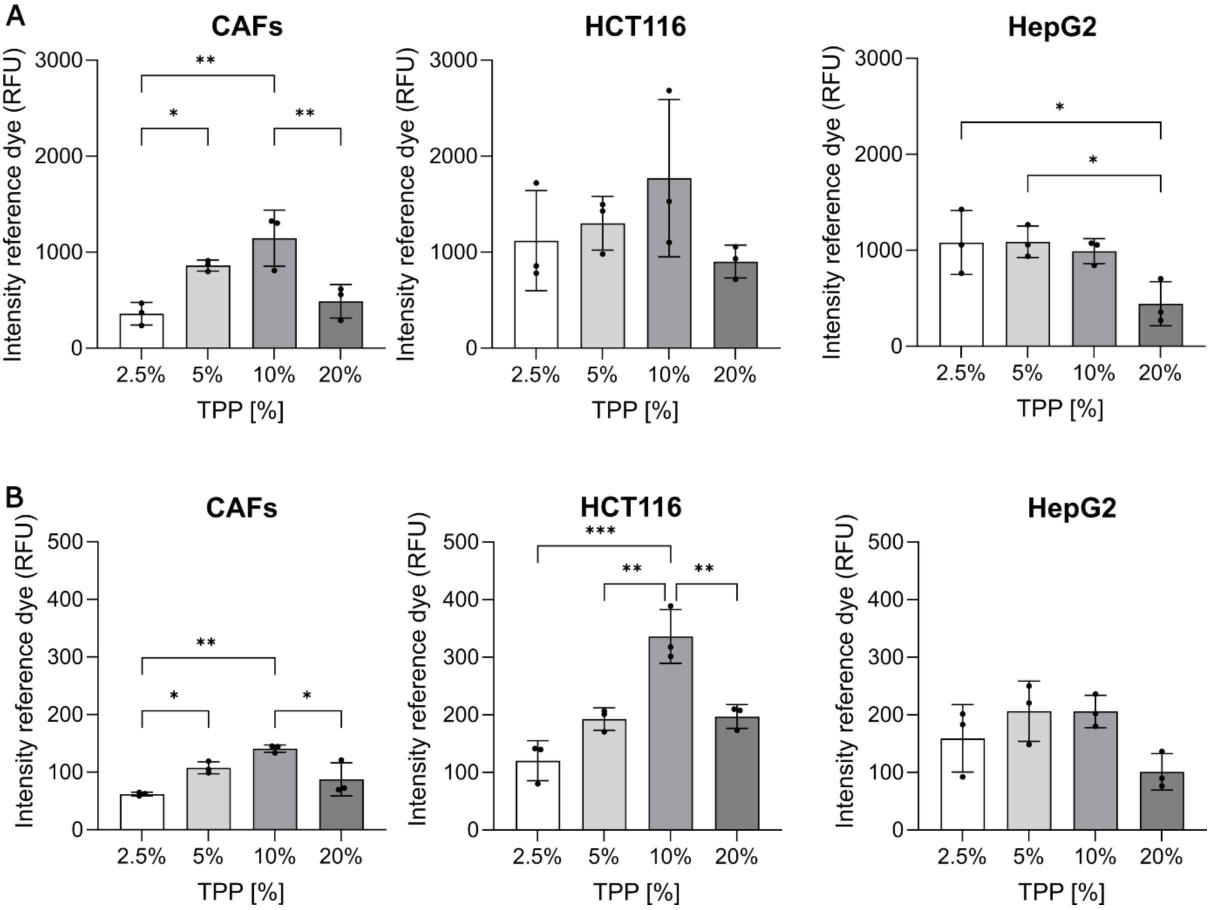


**Figure S18.** Comparison of TPP-NPs staining efficiency in CAFs, HCT116 and HepG2. A: Fluorescence intensity of the reference dye in endosomes/lysosomes. B: Fluorescence intensity of the reference dye undergoing endosomal escape. Graphs show the average of 3 experimental repeats, with each plotted dot the average of 3 images (each 20-25 ROIs) with background subtraction ± SD.

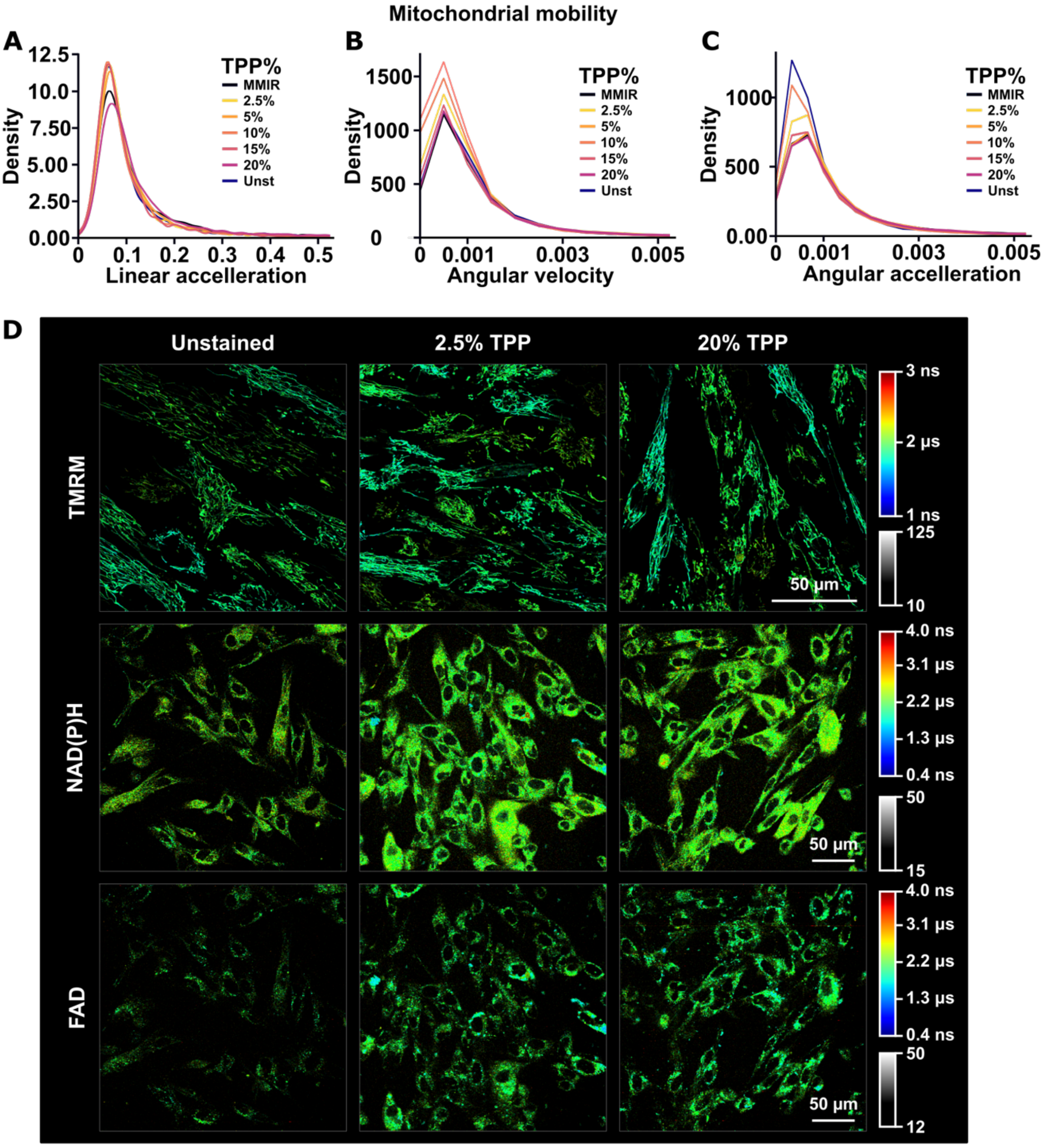


**Figure S19.** Effect of TPP-modified nanoparticles on mitochondrial mobility, expressed in (A) Linear acceleration, (B) Angular velocity and (C) Angular acceleration. (D) Representative images of confocal (1P)-FLIM of TMRM-stained CAF cells line co-stained with PMMA-TPP nanoparticles with low (2.5%) and high (20%) TPP content. Representative images of 2P-FLIM of autofluorescent cofactors (NAD(P)H and FAD in CAFs stained with PMMA-TPP nanoparticles with low (2.5%) and high (20%) TPP content.

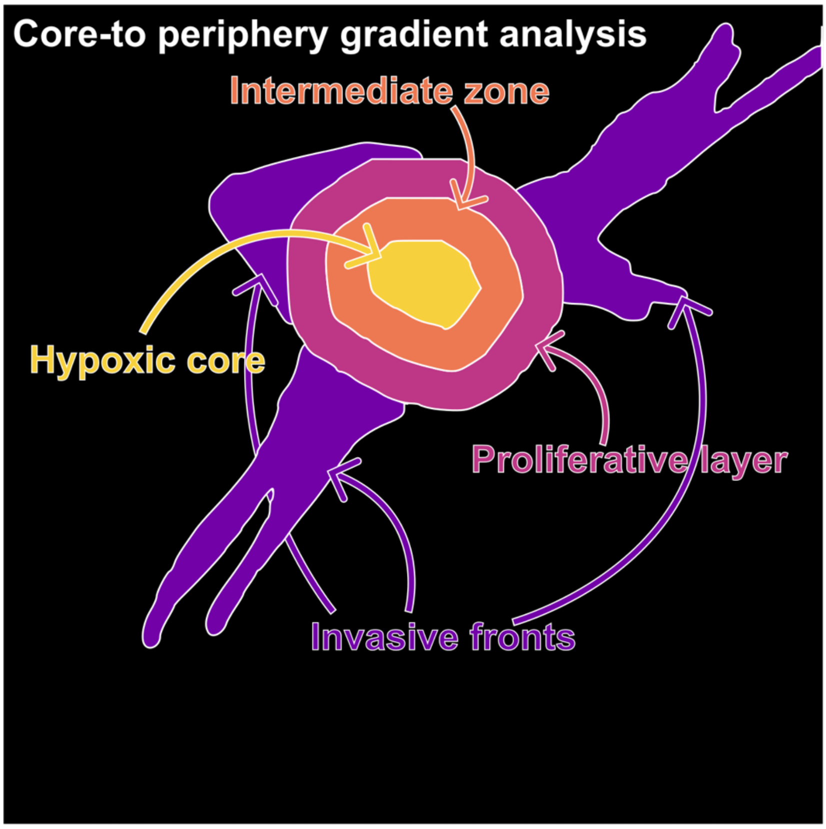


**Figure S20.** Schematic representation of manual ROIs used to separate invasive fronts, and spheroid main body outline. Automatic separation in three concentric zones are generated to separate hypoxic core, intermediate zone and proliferative layer by dividing the equivalent radius by three.

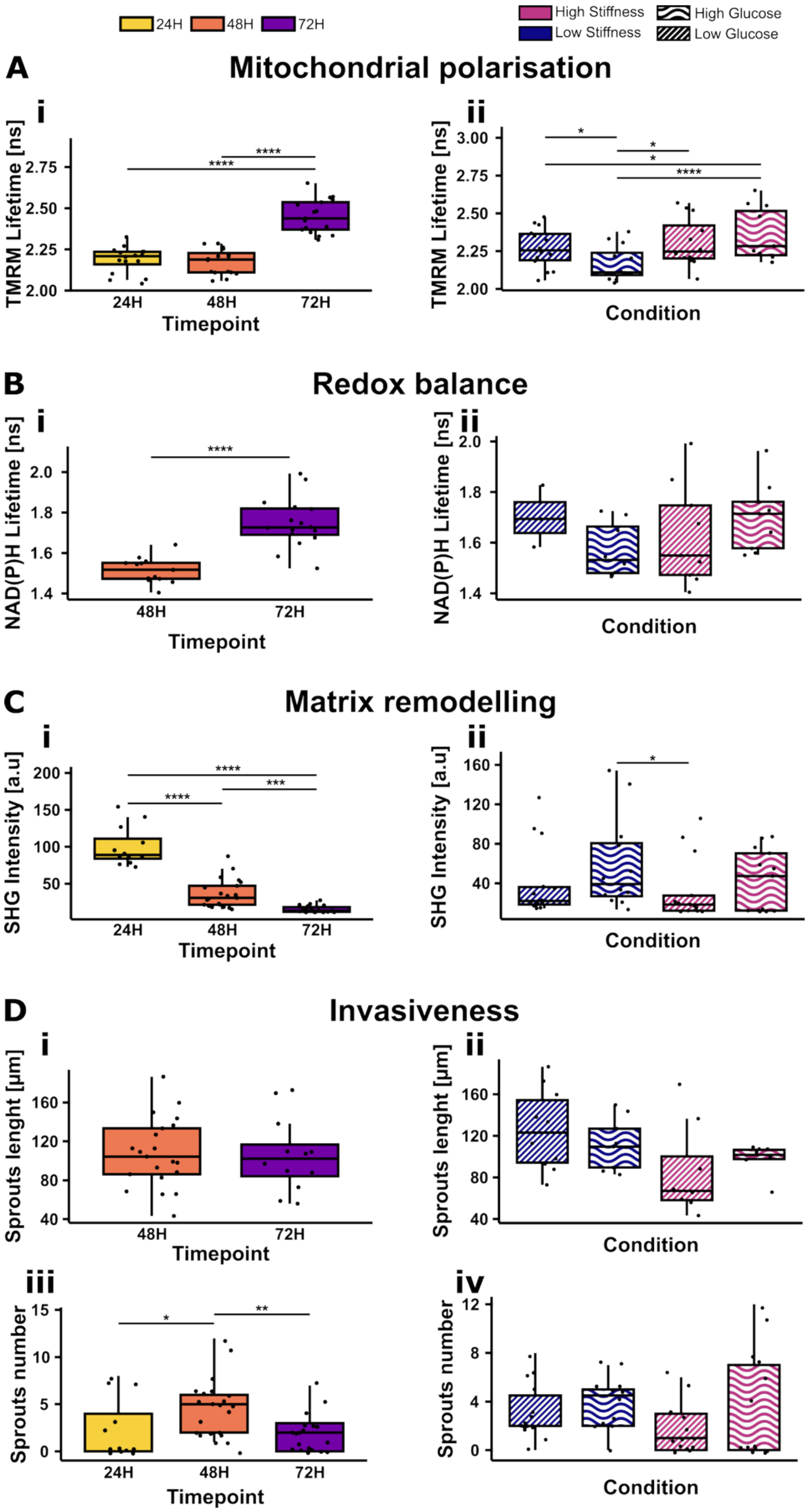


**Figure S21.** (A) Mitochondrial polarisation (TMRM Lifetime) of CAF spheroids embedded in collagen matrix. Time effect (left) and combined effect of culturing conditions (right). (B) Redox balance (NAD(P)H Lifetime) of CAFs spheroids embedded in collagen matrix. Effect over time (left) and of culturing conditions (right). (C) ECM remodelling (SHG intensity) of matrix surrounding CAFs spheroids embedded in collagen matrix. Effect over time (left) and of culturing conditions (right). (D) Sprouts number and length of CAFs spheroids embedded in collagen matrix. Effect over time (left) and of culturing conditions (right). LS = low stiffness (3 mg/mL), HS = high stiffness (6 mg/mL), LG = low glucose (0 mM), HG = high glucose (10 mM). The boxplots show the median and IQR, the whiskers indicate 1.5xIQR, pairwise post-hoc t-tests using approximated degrees of freedom, significance levels are represented as follows: * = p-value < 0.05, ** = p-value < 0.01, *** = p-value < 0.001, **** = p-value < 0.0001.

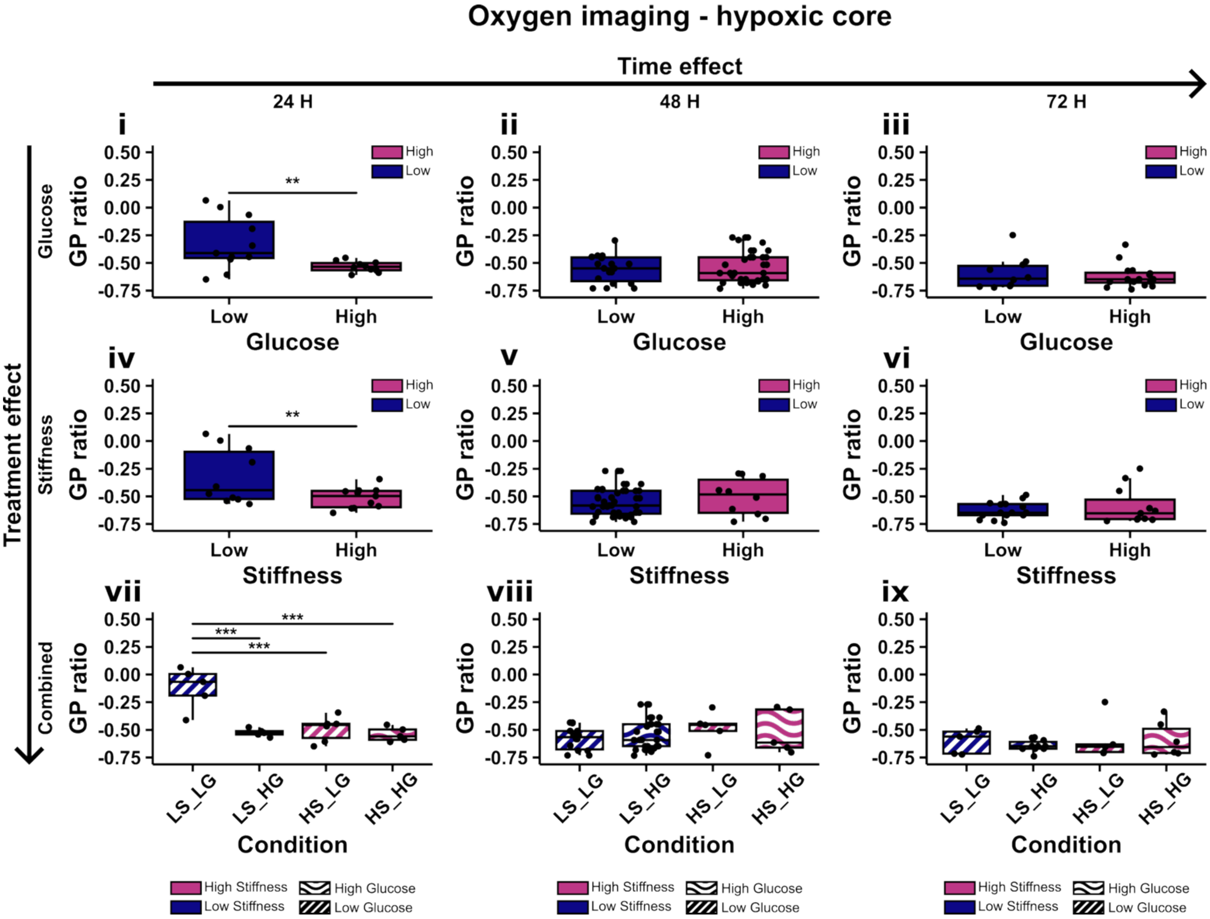


**Figure S22.** Monitoring oxygenation in invasive cancer model (CAFs). Time effect, isolated and combined effect of culture condition on oxygenation of the spheroid core. Only at 24 h high stiffness and high glucose resulted in increased hypoxia. GP ratio $O_2$ imaging is calculated as $(I_{ref}-I_{sens})/(I_{ref}+I_{sens})$, higher values indicate higher $O_2$. LS = low stiffness (3 mg/mL), HS = high stiffness (6 mg/mL), LG = low glucose (0 mM), HG = high glucose (10 mM). The boxplots show the median and IQR, the whiskers indicate 1.5xIQR, pairwise post-hoc t-tests using approximated degrees of freedom, significance levels are represented as follows: * = p-value < 0.05, ** = p-value < 0.01, *** = p-value < 0.001, **** = p-value < 0.0001.

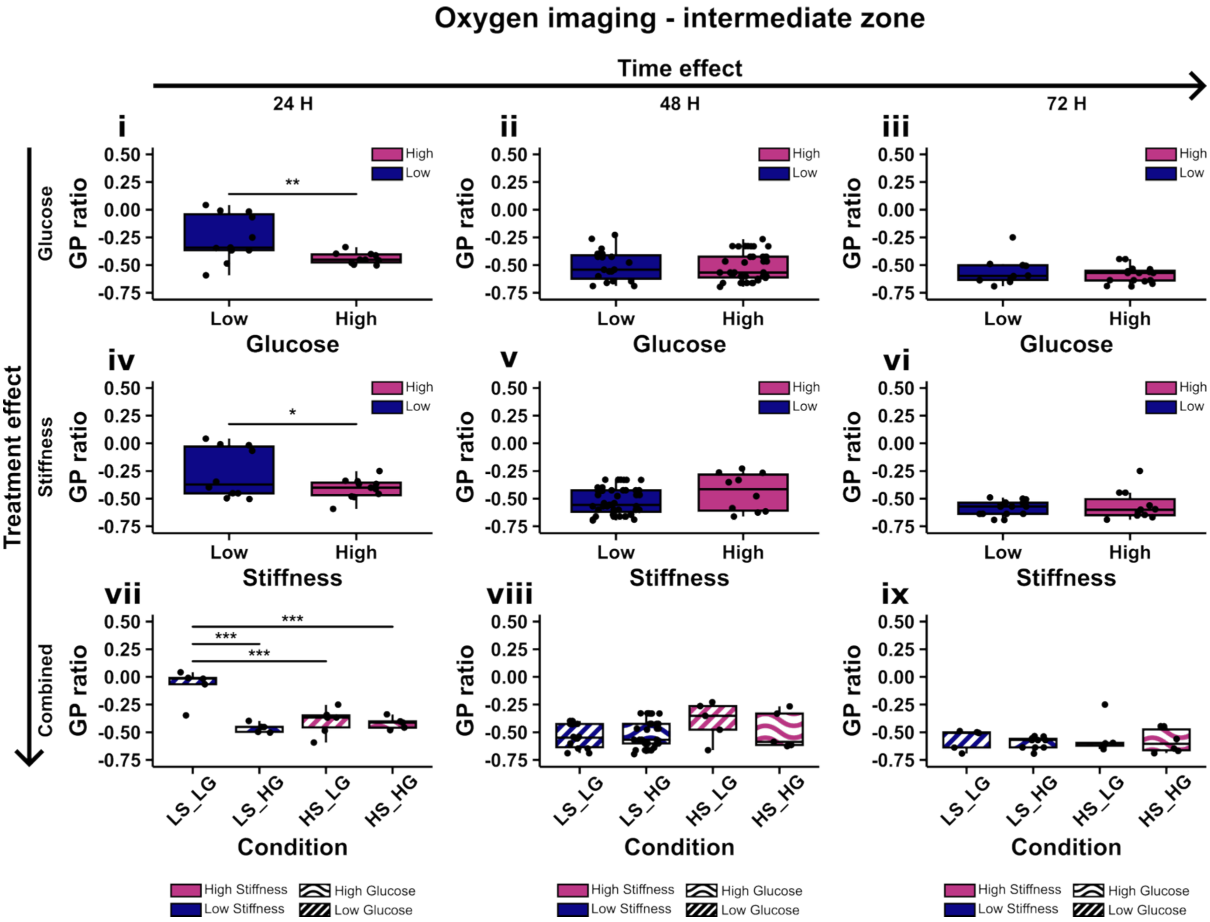


**Figure S23.** Monitoring oxygenation in invasive cancer model (CAFs). Time effect, isolated and combined effect of culture condition on oxygenation of the spheroid intermediate zone. Only at 24 h high stiffness and high glucose resulted in increased hypoxia.GP ratio $O_2$ imaging is calculated as $(I_{ref}-I_{sens})/(I_{ref}+I_{sens})$, higher values indicate higher $O_2$. LS = low stiffness (3 mg/mL), HS = high stiffness (6 mg/mL), LG = low glucose (0 mM), HG = high glucose (10 mM). The boxplots show the median and IQR, the whiskers indicate 1.5xIQR, pairwise post-hoc t-tests using approximated degrees of freedom, significance levels are represented as follows: * = p-value < 0.05, ** = p-value < 0.01, *** = p-value < 0.001, **** = p-value < 0.0001.

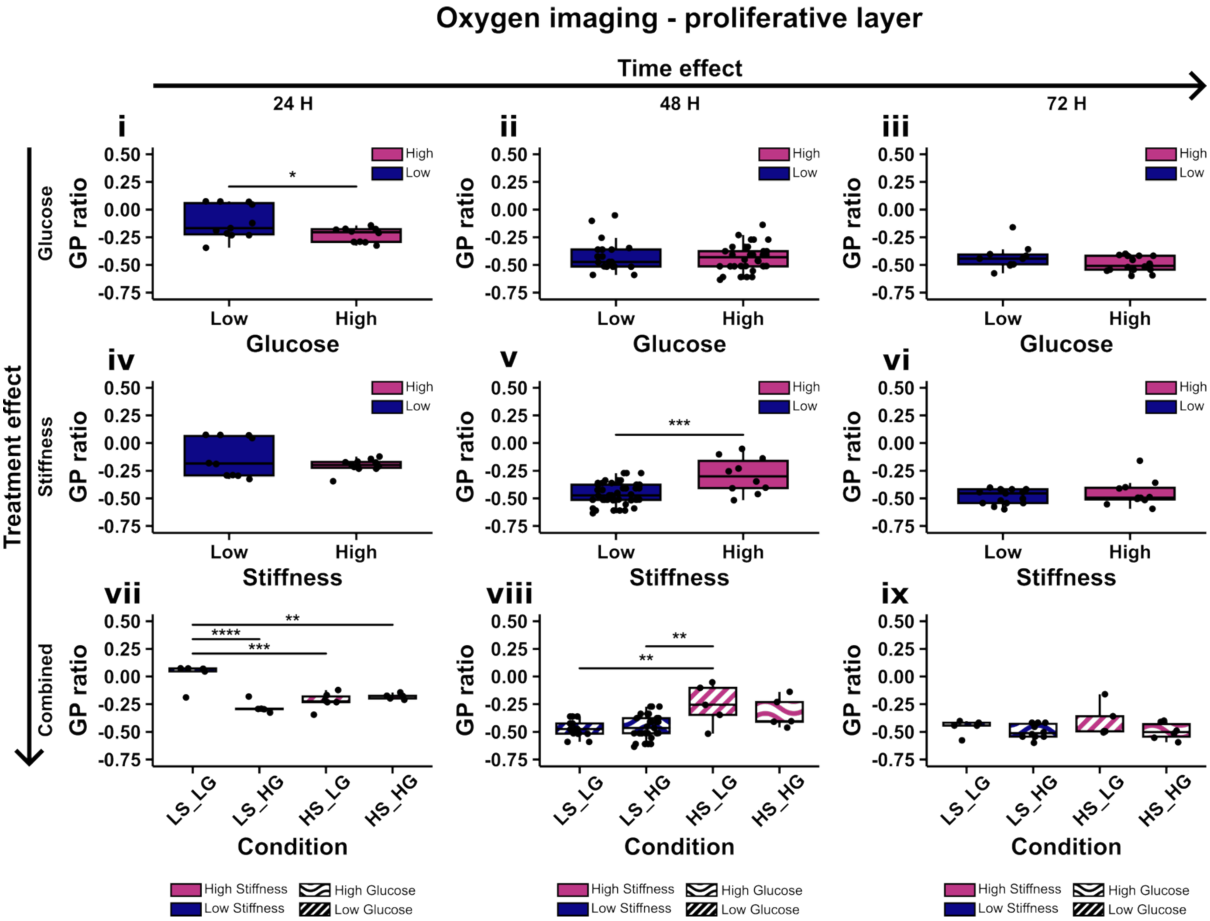



**Figure S24.** Monitoring oxygenation in invasive cancer model (CAFs). Time effect, isolated and combined effect of culture condition on oxygenation of the spheroid proliferative layer. At 24 h high glucose resulted in increased hypoxia, the same effect was observed at 48 h due to high stiffness. GP ratio $O_2$ imaging is calculated as $(I_{ref}-I_{sens})/(I_{ref}+I_{sens})$, higher values indicate higher $O_2$. LS = low stiffness (3 mg/mL), HS = high stiffness (6 mg/mL), LG = low glucose (0 mM), HG = high glucose (10 mM). The boxplots show the median and IQR, the whiskers indicate 1.5xIQR, pairwise post-hoc t-tests using approximated degrees of freedom, significance levels are represented as follows: * = p-value $< 0.05$, ** = p-value $< 0.01$, *** = p-value $< 0.001$, **** = p-value $< 0.0001$.

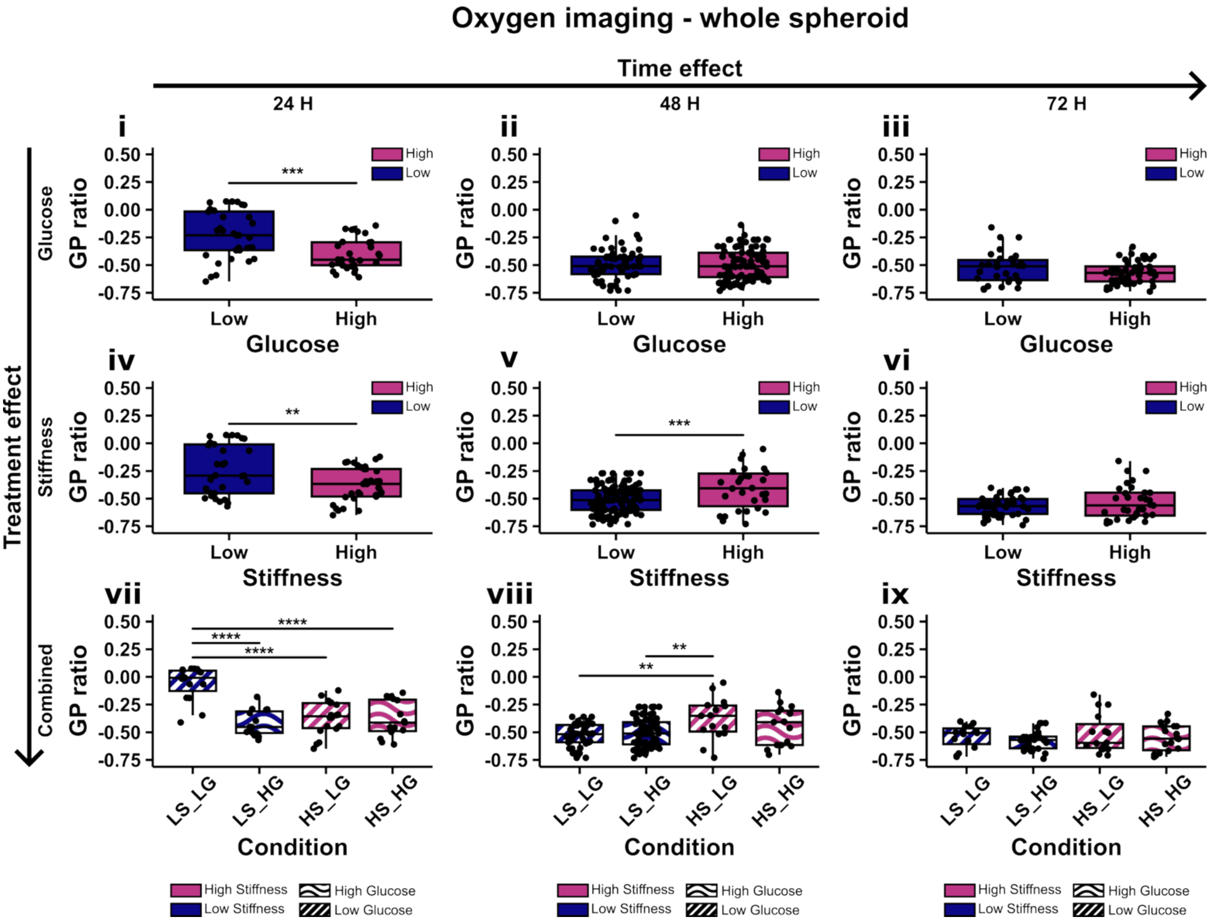



**Figure S25**. Overall oxygenation across spheroids in invasive cancer model (CAFs). Time effect, isolated and combined effect of culture condition on oxygenation of the whole spheroid. At 24 h high stiffness and high glucose resulted in increased hypoxia. At 48 h high stiffness had the opposite effect. GP ratio $O_2$ imaging is calculated as $(I_{ref}-I_{sens})/(I_{ref}+I_{sens})$, higher values indicate higher $O_2$. LS = low stiffness (3 mg/mL), HS = high stiffness (6 mg/mL), LG = low glucose (0 mM), HG = high glucose (10 mM). The boxplots show the median and IQR, the whiskers indicate 1.5xIQR, pairwise post-hoc t-tests using approximated degrees of freedom, significance levels are represented as follows: * = p-value $< 0.05$, ** = p-value $< 0.01$, *** = p-value $< 0.001$, **** = p-value $< 0.0001$.

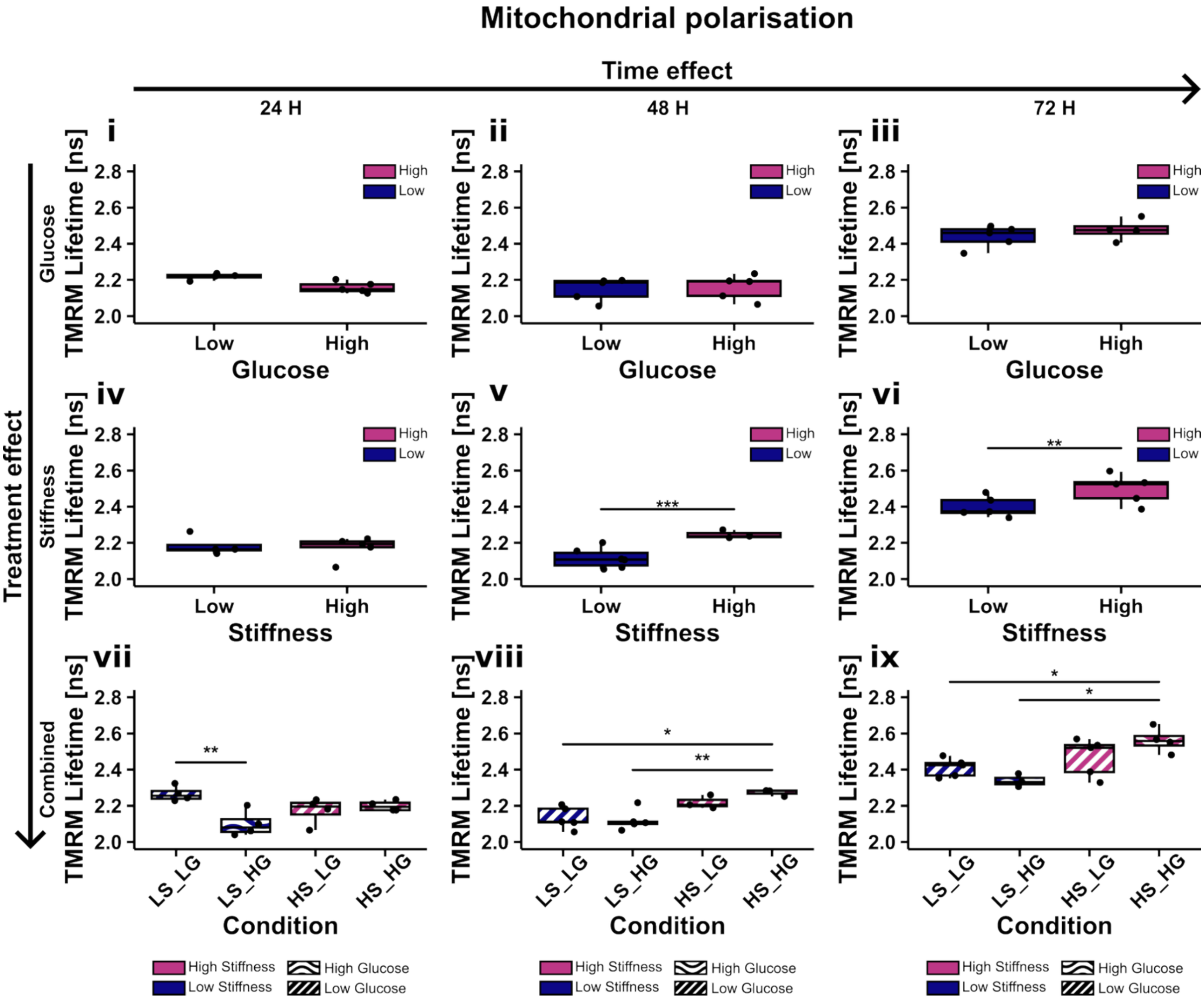


**Figure S26.** Monitoring mitochondrial polarisation in invasive cancer model (CAFs). Time effect, isolated and combined effect of culture condition on TMRM lifetime. At 48 and 72 h high stiffness resulted in lower mitochondrial polarisation. At 24 h, the combination of low glucose and low stiffness resulted in lower mitochondrial polarisation (longer TMRM lifetime indicates lower mitochondrial polarisation). LS = low stiffness (3 mg/mL), HS = high stiffness (6 mg/mL), LG = low glucose (0 mM), HG = high glucose (10 mM). The boxplots show the median and IQR, the whiskers indicate 1.5xIQR, pairwise post-hoc t-tests using approximated degrees of freedom, significance levels are represented as follows: * = p-value $< 0.05$, ** = p-value $< 0.01$, *** = p-value $< 0.001$, **** = p-value $< 0.0001$.

**A**

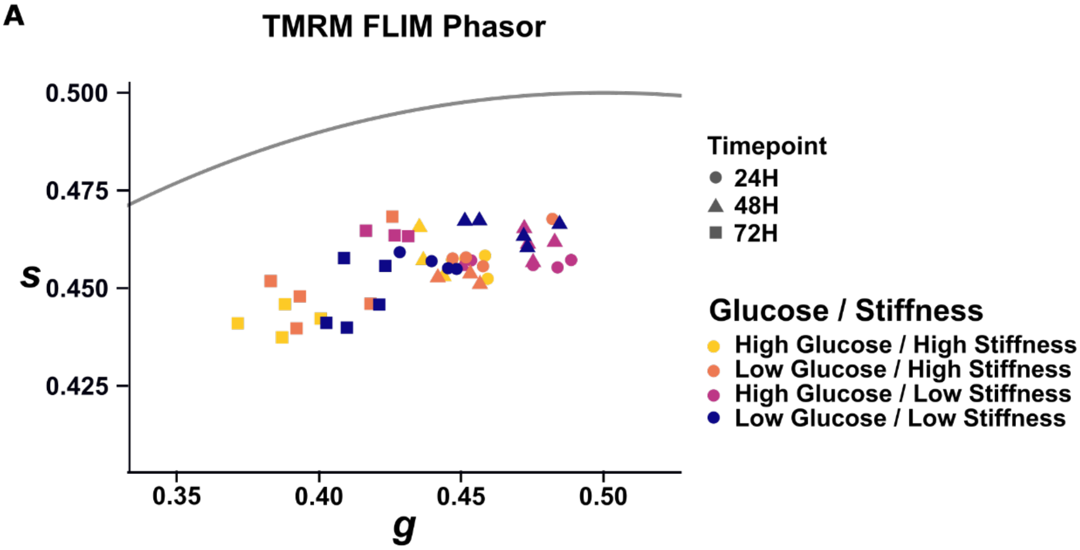


**Figure S27.** Monitoring mitochondrial polarisation in invasive cancer model (CAFs). Phasor plot of TMRM Lifetime 1P-FLIM, effect of timepoint and culture conditions. Each dot is representative on one image. At 72 h we observe a shift of the average lifetime towards longer lifetime indicating lower polarisation.

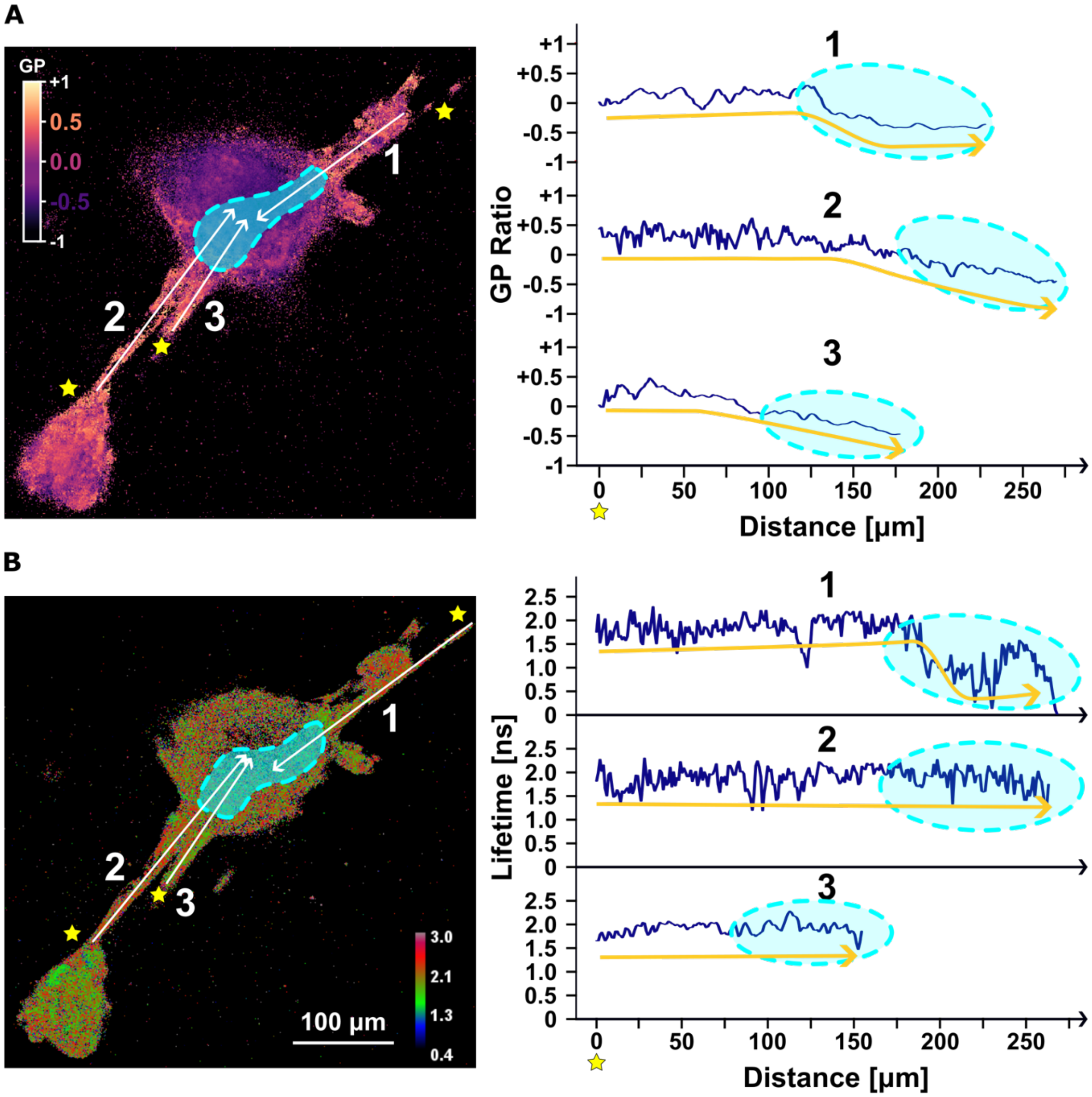



**Figure S28**. Line profiles of GP Ratio oxygenation and mitochondrial polarisation across the sprouting spindles of CAF spheroids, calculated along the highlighted directions and demonstrating (A) gradually decreasing oxygenation towards core of the spheroid (highlighted in blue oval), and (B) relatively constant mitochondrial polarisation visualised with TMRM staining.

### Supplementary Data

**Supplementary Table ST1**. Media composition and passaging for each cell line

| Cell line | Basal medium | Supplements | Passaging ratio | Maximum number of passages |
| --- | --- | --- | --- | --- |
| HCT116 | McCoy’s 5A | 10% FBS, 1 mM pyruvate | 1:10 | 30 |
| CT5.3hTERT CAFs | DMEM | 10% FBS | 1:6 | 20 |
| HepG2 | DMEM | 10% FBS | 1:5 | 30 |

### Supplementary Data

**Supplementary Table ST2**. Acquisition settings and dyes loading for the confocal microscopy with CAF cells.

| Luminescent target | Concentration and incubation time | Excitation | Emission / detector | Pixel dwell time | Accumulations | Pixel size, resolution | Objective and magnification |
|---|---|---|---|---|---|---|---|
| MitoTracker Green - intensity, colocalisation (2D) | 200 nM, 1 h | 488 nm (1P) | 500 - 550 nm, HyD S | 7.6125 µs | - | 0.28 µm/pixel, 512 x 512 | HC PL APO CS2 40x/1.25 NA glycerol; optical zoom 2x |
| Aza-BODIPY (O2-sensitive nanoparticles) - intensity, colocalisation (2D) | 10 ug/mL (overnight) | 650 nm (1P) | 666 - 700 nm, HyD X | 7.6125 µs | - | 0.28 µm/pixel, 512 x 512 | HC PL APO CS2 40x/1.25 NA glycerol; optical zoom 2x |
| TMRM - intensity, colocalisation (2D) | 10 nM, 15 minutes and during imaging | 540 nm (1P) | 556 - 608 nm, HyD X | 7.6125 µs | - | 0.28 µm/pixel, 512 x 512 | HC PL APO CS2 40x/1.25 NA glycerol; optical zoom 2x |
| TMRM - intensity time-lapse (2D) | 10 nM, 15 minutes and during imaging | 546 nm (1P) | 570 - 600 nm, HyD X | 0.7625 µs | 7 frames, one every 1,499 s | 0.09 µm/pixel, 1024 x 1024 | HC PL APO CS2 40x/1.25 NA glycerol; optical zoom 3x |
| TMRM - lifetime (2D) | 10 nM, 15 minutes and during imaging | 546 nm (1P) | 570 - 600 nm, HyD X | 0.7625 µs | - | 0.14 µm/pixel, 1024 x 1024 | HC PL APO CS2 40x/1.25 NA glycerol; optical zoom 2x |
| NAD(P)H - lifetime (2D) | - | 740 nm (2P) | 397 - 475 nm, HyD NDD | 2.8 µs | 10 line accumulations | 0.57 µm/pixel, 512 x 512 | HC PL APO CS2 40x/1.25 NA glycerol; optical zoom 1x |
| FAD - lifetime (2D) | - | 740 nm (2P) | 535 - 600 nm, HyD NDD | 2.8 µs | 10 line accumulations | 0.57 µm/pixel, 512 x 512 | HC PL APO CS2 40x/1.25 NA glycerol; optical zoom 1x |
| Aza-BODIPY (O2-sensitive nanoparticles) - O2 imaging (sprouting) | 20 ug/mL (overnight) | 614 nm (1P) | 670 - 690 nm, HyD X | 7.6125 µs | 2 line accumulations | 0.91 µm/pixel, 512 x 512 | HC FLUOTAR L VISIR 25x/0.95 NA water; optical zoom 1x |
| PtTPTBPF (O2-sensitive nanoparticles) - O2 imaging (sprouting) | 20 ug/mL (overnight) | 614 nm (1P) | 730 - 790 nm, HyD R | 7.6125 µs | 2 line accumulations | 0.91 µm/pixel, 512 x 512 | HC FLUOTAR L VISIR 25x/0.95 NA water; optical zoom 1x |
| TMRM - lifetime (sprouting) | 10 nM, 15 minutes and during imaging | 552 nm (1P) | 570 - 590 nm, HyD X | 7.6125 µs | 4 line accumulations | 0.91 µm/pixel, 512 x 512 | HC FLUOTAR L VISIR 25x/0.95 NA water; optical zoom 1x |
| NAD(P)H - lifetime (sprouting) | - | 790 nm (2P) | 415 – 475 nm, HyD NDD | 7.6125 µs | 8 line accumulations | 0.91 µm/pixel, 512 x 512 | HC FLUOTAR L VISIR 25x/0.95 NA water; optical zoom 1x |
| SHG - intensity (sprouting) | - | 800 nm (2P) | 395 - 405 nm, HyD NDD | 7.6125 µs | 8 line accumulations | 0.91 µm/pixel, 512 x 512 | HC FLUOTAR L VISIR 25x/0.95 NA water; optical zoom 1x |
| PtTPTBPF (O2-sensitive nanoparticles) – excitation spectra | 10 ug/mL (overnight) | 690 – 1031 nm (2P) | 450 – 465 nm, HyD X | 2.0625 µs | 2 line accumulations | 0.28 µm/pixel, 512 x 512 | HC PL APO CS2 40x/1.25 NA glycerol; optical zoom 2x |
| PtTPTBPF (O2-sensitive nanoparticles) – emission spectra | 10 ug/mL (overnight) | 960 nm (2P) | 440 - 782 nm, HyD X | 2.0625 µs | 2 line accumulations | 0.28 µm/pixel, 512 x 512 | HC PL APO CS2 40x/1.25 NA glycerol; optical zoom 2x |

### Supplementary Data

**Supplementary Table ST3**. Acquisition settings and dyes loading for the confocal microscopy with HCT116 and HepG2 cell lines.

| Cell line | Luminescent target | Concentration and incubation time | Excitation | Emission / detector | Pixel dwell time | Accumulations | Pixel size, resolution | Objective and magnification |
|---|---|---|---|---|---|---|---|---|
| HCT 116 (ATCC) | MitoTracker Green - intensity, colocalisation (2D) | 200 nM, 1 h | 488 nm (1P) | 500 - 550 nm, HyD S | 7.6125 µs | - | 0.28 µm/pixel, 512 x 512 | HC PL APO CS2 40x/1.25 NA glycerol; optical zoom 2x |
| | Aza-BODIPY (O2-sensitive nanoparticles) - intensity, colocalisation (2D) | 20 ug/mL (overnight) | 650 nm (1P) | 666 - 700 nm, HyD X | 7.6125 µs | - | 0.28 µm/pixel, 512 x 512 | HC PL APO CS2 40x/1.25 NA glycerol; optical zoom 2x |
| | TMRM - intensity, colocalisation (2D) | 10 nM, 15 minutes and during imaging | 540 nm (1P) | 556 - 608 nm, HyD X | 7.6125 µs | - | 0.28 µm/pixel, 512 x 512 | HC PL APO CS2 40x/1.25 NA glycerol; optical zoom 2x |
| HepG2 | MitoTracker Green - intensity, colocalisation (2D) | 200 nM, 1 h | 488 nm (1P) | 500 - 550 nm, HyD S | 7.6125 µs | - | 0.28 µm/pixel, 512 x 512 | HC PL APO CS2 40x/1.25 NA glycerol; optical zoom 2x |
| | Aza-BODIPY (O2-sensitive nanoparticles) - intensity, colocalisation (2D) | 20 ug/mL (overnight) | 650 nm (1P) | 666 - 700 nm, HyD X | 7.6125 µs | - | 0.28 µm/pixel, 512 x 512 | HC PL APO CS2 40x/1.25 NA glycerol; optical zoom 2x |
| | TMRM - intensity, colocalisation (2D) | 10 nM, 15 minutes and during imaging | 540 nm (1P) | 556 - 608 nm, HyD X | 7.6125 µs | - | 0.28 µm/pixel, 512 x 512 | HC PL APO CS2 40x/1.25 NA glycerol; optical zoom 2x |

**Supplementary Table ST4**. Acquisition settings for the confocal and multiphoton setup for $O_2$ calibration in CAFs spheroids (ratio, GP and PLIM based).

| Luminescent species | Excitation | Emission / detector | Pixel dwell time | Accumulations | Pixel size, resolution | Objective and magnification |
|---|---|---|---|---|---|---|
| Aza-BODIPY (O2-sensitive nanoparticles) - ratio and GP | 633 nm (1P) | 650 - 690 nm, internal detector | 65.54 µs | 2 frames | 0.52 µm/pixel, 512 x 512 | C-Achroplan W Korr M27 32x/0.85 NA water |
| PtTPTBPF (O2-sensitive nanoparticles) - ratio and GP | 770 nm (2P) | 690 HP, NDD BiG2.0 GaAsP PMT detector | 65.54 µs | 2 frames | 0.52 µm/pixel, 512 x 512 | C-Achroplan W Korr M27 32x/0.85 NA water |
| PtTPTBPF O2-sensitive nanoparticles - PLIM | 770 nm (2P) | 690 HP, NDD BiG2.0 GaAsP PMT detector | 177.32 µs (laser delay 6 µs, laser ON 30 µs [2]) | 8 frames | 1.04 µm/pixel, 256 x 256 | C-Achroplan W Korr M27 32x/0.85 NA water |

### Supplementary Data

**Supplementary Table ST5**. Stern-Volmer fits results of the calibration performed in cuvette and reported in Fig. 1E (Water and 10% FBS medium) and in fixed spheroids presented in Fig. 4E. Conversion of $K_{sv}$ from $kPa^{-1}$ to $µM^{-1}$ was carried out using the formula $K_{SV}^{µM^{-1}} = \frac{K_{SV}^{kPa^{-1}}}{10^3 * k_H}$ assuming $k_H = 1.3 \times 10^{-5}$ mol $m^{-3}$ $Pa^{-1}$.

| Medium | Fit model | $f_1$ | $f_2$ | $K_{sv,1}$ | $K_{sv,2}$ | $R^2$ |
| --- | --- | --- | --- | --- | --- | --- |
| Water (cuvette) | Linear | - | - | 0.00077 $µM^{-1}$, (0.0710 ± 0.0046 $kPa^{-1}$) | - | 0.94 |
| Water (cuvette) | Simplified two-site | 0.74 ± 0.026 | 0.26 ± 0.026 | 0.0123 $µM^{-1}$, (0.16 ± 0.018 $kPa^{-1}$) | - | >0.99 |
| Water (cuvette) | Full two-site | 0.36 ± 0.096 | 0.64 ± 0.096 | 0.0342 $µM^{-1}$, (0.444 ± 0.201 $kPa^{-1}$) | 0.00231 $µM^{-1}$, (0.030 ± 0.008 $kPa^{-1}$) | >0.99 |
| 10% FBS (cuvette) | Linear | - | - | 0.00254 $µM^{-1}$, (0.033 ± 0.002 $kPa^{-1}$) | - | 0.96 |
| 10% FBS (cuvette) | Simplified two-site | 0.62 ± 0.019 | 0.38 ± 0.019 | 0.00615 $µM^{-1}$, (0.080 ± 0.0053 $kPa^{-1}$) | - | >0.99 |
| 10% FBS (cuvette) | Full two-site | 0.30 ± 0.080 | 0.70 ± 0.080 | 0.0123 $µM^{-1}$, (0.16 ± 0.044 $kPa^{-1}$) | 0.00108 $µM^{-1}$, (0.014 ± 0.003 $kPa^{-1}$) | >0.99 |
| PBS (spheroids) | Linear | - | - | 0.0017 $µM^{-1}$ | - | 0.83 |
| PBS (spheroids) | Simplified two-site | 0.36 | 0.64 | 0.011 $µM^{-1}$ | 0.00 $µM^{-1}$ | >0.99 |
| PBS (spheroids) | Full two-site | 0.36 | 0.64 | 0.011 $µM^{-1}$ | 0.00 $µM^{-1}$ | >0.99 |
